# The Ebola Virus Cellular Ubiquitination Landscape Reveals VAMP8 Ubiquitination as a Switch Between the Antiviral Interferon Response and Proviral Autophagy

**DOI:** 10.64898/2026.12.03.771283

**Authors:** Yoatzin Peñaflor-Téllez, Padmanava Behera, Joaquín Moreno-Contreras, Tarani Kanta Barman, Shailendra Chauhan, Mariano A. García-Blanco, William K. Russell, Jeffrey R. Johnson, Alexander Bukreyev, Ricardo Rajsbaum

## Abstract

Ebola virus (EBOV) is a highly pathogenic virus that causes severe human disease. Cellular protein posttranslational modification pathways, including ubiquitination, can serve as on/off switches to regulate immune signaling pathways and virus replication. Here, to gain a global understanding of how EBOV dysregulates the cellular response, we performed a Mass Spectrometry analysis of EBOV infected primary human renal proximal tubule epithelial cells (RPTECs), to identify ubiquitinated proteins during infection. We compared ubiquitination changes upon infection with wild type EBOV (WT EBOV) and a recombinant VP35 mutant virus (EBOV/VP35m) that has reduced ability to inhibit the type-I Interferon response (IFN-I). As expected, we found that infection with EBOV/VP35m results in a larger number of differentially modified sites than WT EBOV. Importantly, EBOV infection increased the abundance of K63-linked polyubiquitin chains, which are known to play important roles in signaling pathways, and a reduction of the proteasome-related K48-linked polyubiquitin chains. Ontology analysis identified enrichment of membrane proteins as undergoing changes in ubiquitination upon infection. From these analyses, VAMP8, a SNARE protein involved in the IFN-I response and autophagosome-lysosome fusion, was found ubiquitinated on residues K47 and K59, during EBOV infection. SNARE ubiquitination changes were also observed *in vivo*, and in different tissues from infected non-human primates. We identified TRIM6 as the E3-ligase that ubiquitinates VAMP8. VAMP8 mutations that have reduced ubiquitination correlated with reduced antiviral IFN-I signaling. In contrast, these VAMP8 mutations showed increased autophagy flux, associated with increased virus replication, suggesting that non-ubiquitinated VAMP8 promotes virus replication. These findings suggest ubiquitination as a switch that balances different protein functions in innate immunity and virus replication, and provide a comprehensive resource of host and viral ubiquitination substrates that could serve as therapeutic targets.

**Author Summary:** Ebola virus (EBOV) is a highly pathogenic virus that causes severe human disease with 25 to 90% case-fatality rates. Pathogenicity is known to be caused by severe immune dysregulation. To avoid damaging hyperinflammation, immune signaling is tightly regulated by posttranslational modifications, including ubiquitination. Understanding how these pathways are modulated could provide host targets to control damaging inflammation. Here, we determined a global view of the ubiquitination landscape during EBOV infection using a relevant primary human renal cell type. We identified changes in ubiquitination of proteins involved in immune response, metabolic modulators and endocytosis, which are key players in virus replication or antiviral activity. We report that the function of VAMP8, a SNARE involved in vesicular-mediated protein transport, IFN-I signaling and autophagy, is regulated by ubiquitination. This work provides evidence that the virus can dynamically repurpose the host ubiquitin machinery to increase replication. The ubiquitinome reported here could provide new host targets for therapeutic interventions.

## Introduction

*Orthoebolaviruses* (*Filoviridae* family) are enveloped, negative-sense single-stranded RNA viruses that can cause Ebola virus disease (EVD) (1). Most outbreaks across Africa are caused by *Orthoebolavirus zairense* (Ebola virus, EBOV) (2–4) a highly pathogenic virus that can trigger lethal hemorrhagic fever in humans (1). Because of its high pathogenicity and transmissibility, outbreaks pose an important public health risk. Although both vaccines and monoclonal antibody therapies exist against EBOV, protection against disease is limited and there is a risk that resistant strains will emerge. Moreover, it remains unclear whether the current vaccines and antivirals are effective against other related highly pathogenic filoviruses, including Sudan virus (SUDV), Bundibugyo virus (BDBV) and Marburg virus (MARV). Together highlighting the need for a better understanding of the mechanisms that drive filovirus disease (FVD).

One of the major mechanisms underlying EVD is immune dysregulation, which is associated with a cytokine storm and increased systemic inflammation, leading to endothelial damage and multi-organ failure (5). Although previous studies have examined the mechanisms by which EBOV causes immune dysregulation, the global role of cellular posttranslational modifications (PTM) by ubiquitination during EBOV infection has not been determined. Since ubiquitination can regulate innate immune signaling pathways, a systematic view of the ubiquitination landscape may provide valuable insight into how EBOV co-opts this PTM machinery to replicate successfully and cause immune dysregulation, while evading antiviral responses.

Protein ubiquitination is the conjugation of the carboxy-terminal glycine residue of ubiquitin, most commonly to an acceptor lysine residue of the target protein, via an isopeptide bond. This modification is possible due to a complex system of three types of enzymes: an E1-activating enzyme, an E2-conjugating enzyme and an E3-ubiquitin ligase, which together transfer ubiquitin to a substrate protein in an ATP-dependent manner (6). The E3 ligases are particularly important because they are responsible for the specific recognition of the substrate protein. For this reason, more than 600 E3-ligases have been described. Although no consensus sequence has been determined that reliably predicts ubiquitination, proteomic assays show that thousands of ubiquitinated lysine residues are present in mammalian cells at any given time, pointing to the importance of ubiquitination in regulating homeostasis.

Since ubiquitin itself has seven lysine residues (K6, K11, K27, K29, K33, K48, and K63), the E2-E3 complex assembles ubiquitin monomer into polyubiquitin chains linked through a specific lysine residue (7). These polyubiquitin chains have different three-dimensional conformations, which allow specific interactions with ubiquitin-binding domains (UBDs) present on Ub-interacting proteins. Moreover, ubiquitin chains can be removed from a modified protein by deubiquitinating enzymes (8) making protein ubiquitination a highly dynamic process.

While the most studied function of protein ubiquitination is the degradation through K48-linked polyubiquitination and the proteasome system (9), it is also known to play crucial roles in many cellular processes, including trafficking, subcellular location, enzymatic activity, cell differentiation and immune signaling. In particular, ubiquitination modulates the activity of type I Interferon (IFN-I) signaling components, thereby regulating the antiviral response (10). Therefore, the ubiquitination process can also be hijacked by viruses to enhance replication or to antagonize the antiviral response. Previous reports have demonstrated the importance of viral protein ubiquitination during EBOV replication cycle, for example, VP40 ubiquitination is necessary for viral particle egress (11, 12). Furthermore, we previously reported that VP35 ubiquitination by the TRIM6 E3 ligase enhances VP35 function as a cofactor of the viral polymerase, resulting in increased viral RNA transcription and ultimately replication (13, 14). In addition, non-covalent interaction between unanchored K63-linked polyubiquitin chains and VP35 promotes interactions with NP to aid in viral RNA synthesis and viral replication (15). Together, these reports provide evidence that EBOV is efficient at hijacking the host ubiquitination system to promote pathogenesis. However, less is known about the ubiquitination changes that host proteins (the “ubiquitinome”) undergo during infection, either to slow down virus replication or to aid its progression. This information could help inform the development of broad-spectrum host-directed antiviral and/or anti-inflammatory treatments.

In this work we report the cellular and viral ubiquitination landscape during EBOV infection in two different physiologically relevant systems: primary human renal proximal tubule epithelial cells (RPTECs) and in cynomolgus macaques *Macaca fascicularis*. Pathway analysis of differential ubiquitination upon EBOV infection revealed modulation of several pathways, including endocytosis and SNARE-mediated vesicular transport, in which the VAMP8 protein participates. We therefore focused on VAMP8 and showed, using both infectious EBOV and transcription/replication-competent virus-like particles (trVLPs), that it plays specific roles in EBOV replication depending on its ubiquitination status: non-ubiquitinated VAMP8 promotes autophagy and virus replication, whereas ubiquitinated VAMP8 enhances IFN-I signaling. Consistent with these effects, VAMP8 ubiquitination is dynamically regulated over the course of infection, decreasing early 8 hours post infection (h.p.i.) and increasing at later stages (24 h.p.i.). We therefore propose that VAMP8 ubiquitination acts as a molecular switch that favors a proviral, autophagy-dependent state early in infection and shifts toward an antiviral, IFN-I-dependent state at later stages. This work unveils the ubiquitinome of EBOV-infected cells, opening new avenues to better understand virus replication and the host response to infection, and may uncover key targets for future treatments.

## Results

### The Cellular Ubiquitination Landscape during EBOV infection

Although proteome and interactome studies of EBOV-infected cells have been reported (16–18), to our knowledge no study has systematically quantified the overall repertoire of ubiquitinated proteins in EBOV-infected cells, and particularly not in primary cells. To determine the ubiquitination landscape, we infected primary RPTECs with parental wild-type (WT) EBOV. Since EBOV strongly inhibits the IFN-I antiviral response, we compared the effects between cells infected with WT-EBOV (Mayinga strain) and a recombinant VP35 mutant (EBOV/VP35m, same background strain), which contains mutations in its interferon-inhibiting domain resulting in reduced IFN-antagonist function (19–21). Total cell lysate protein extracts were digested with trypsin and enrichment for K-ε-Glycine-Glycine (GG) peptides were performed, followed by Mass Spectrometry (MS) analysis (Fig. 1A). Approximately 3,000 ubiquitination sites were quantified across all samples (Fig. 1B, and S1 table), with little variation between mock-treated and infected cells for either WT EBOV or EBOV/VP35m virus. Even though the total number of ubiquitination events remained largely constant, we detected upregulated and downregulated changes in specific lysine residues upon infection with both viruses at both 8 and 24 hours post-infection (h.p.i.) (Fig. 1C). These changes were modest at 8 h.p.i. and more pronounced at 24 h.p.i., suggesting that ubiquitination is modulated throughout EBOV replication.

**Figure 1.**
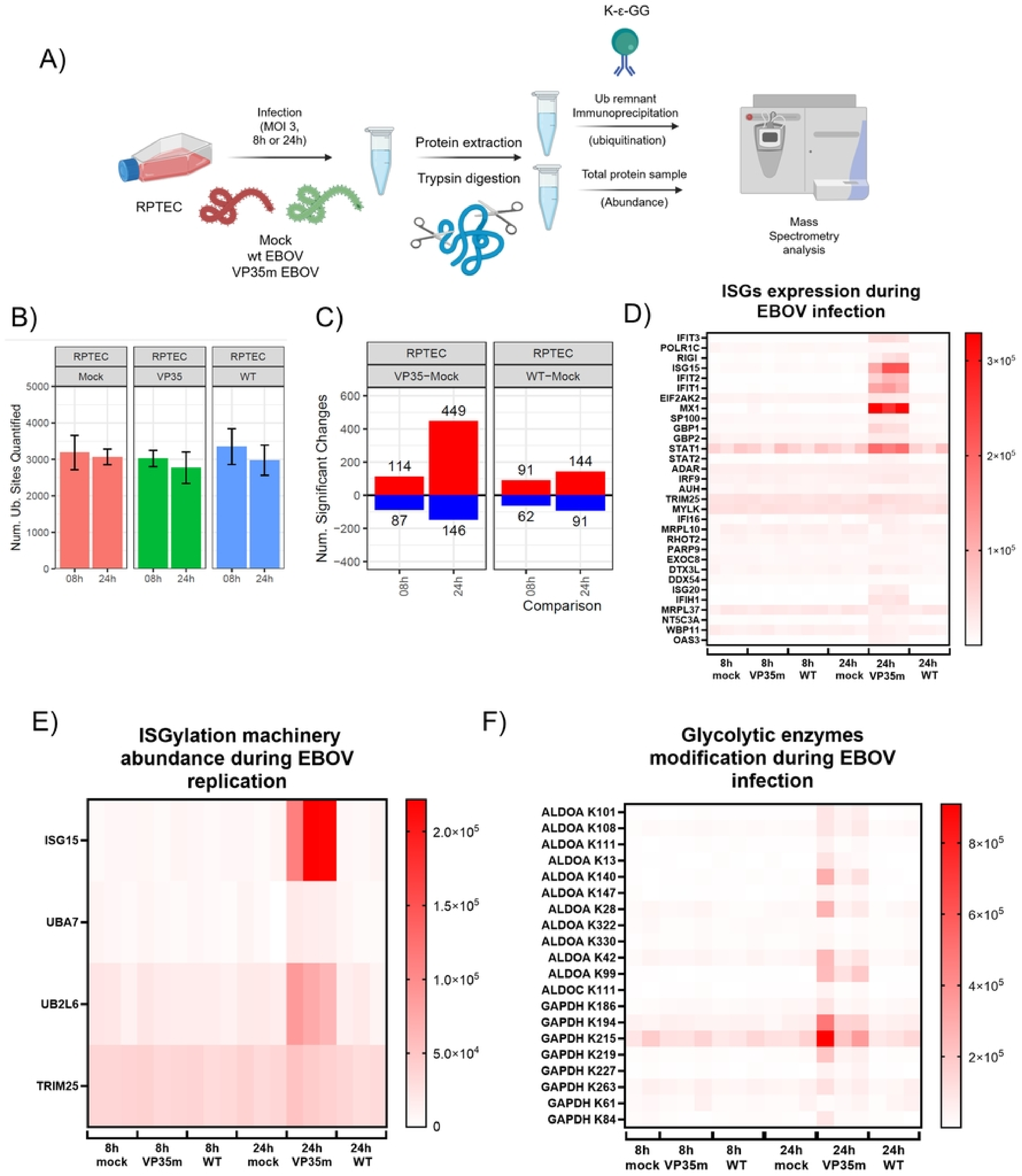
Ubiquitinome landscape changes during EBOV replication. A) Workflow for protein purification and ubiquitination enrichment for mass spectrometry analysis. RPTEC cells from 3 separate donors were infected with EBOV WT or EBOV/VP35m at a MOI of 3 for 8 or 24 hours before protein extraction and trypsin digestion. Total protein extract was then digested with trypsin and analyzed for mass spectrometry for abundance or ubiquitination. GG remnant-containing peptides were enriched with antibody previously to mass spectrometry and bioinformatic analysis for determination of differential ubiquitination. B) Total number of ubiquitination sites detected through mass spectrometry analysis in mock, EBOV WT-infected and VP35m-infected cells at indicated times. C) Number of differential ubiquitination residues during WT and VP35m EBOV infection at indicated times. D) Heatmap of ISG abundance during EBOV infection (raw counts). E) Heatmap of ISG15 and E1, E2 and E3 ISGylases during EBOV infection. F) GG-linkage remnant quantification of lysine residues from ALDOases, and GAPDH during EBOV infection.

### Distinguishing Ubiquitination from ISGylation

A caveat of GG-remnant profiling is that the K-ε-GG signature left after trypsin digestion is identical for ubiquitin, NEDD8, a proteinaceous PTM that is considerably less common than ubiquitination (22), and for ISG15, a ubiquitin-like PTM that is strongly induced upon IFN-I pathway activation (23, 24). Because the EBOV/VP35m induces high levels of IFN-I, the GG-modified residues detected in EBOV/VP35m-infected RPTECs could reflect ubiquitination, ISGylation, or both. Consistent with ability of the EBOV/VP35m to induce IFN-I, protein abundance data from VP35m-infected cells at 24 h.p.i. showed a large increase in ISG15 alongside other ISGs when compared with mock and WT EBOV infection (Fig. 1D). Accordingly, the ISG15 conjugation machinery, including the E1 ISG-activating enzyme UBA7, the E2 ISG-conjugating enzyme UBE2L6 and the E3 ubiquitin and ISGylating ligase TRIM25, was upregulated at the same timepoint (Fig. 1E), confirming activation of the IFN-I pathway. Consistent with these results, glycolytic enzymes reported to be ISGylated during IFN treatment or viral infection, such as ALDOA, ALDOC, and GAPDH (25, 26), showed increased modification of lysine residues exclusively in EBOV/VP35m infection at 24 h (Fig. 1F). In contrast, WT EBOV infection did not induce ISGs (Fig. 1D), the ISGylation machinery (Fig. 1E), nor increased the modification of these glycolytic enzymes (Fig. 1F), indicating that WT EBOV efficiently suppresses IFN-I activation and suggests that the ISG15 system is not significantly engaged during WT EBOV infection. Therefore, the GG-remnant changes detected in WT-infected cells most likely represent ubiquitination. Based on these findings, we focused the remainder of the study on the WT EBOV, since these changes most likely represents ubiquitination. Together, these results show that there is a differential ubiquitinome during EBOV replication when compared with non-infected cells.

### Overall K63-linked Polyubiquitin Chains are Increased During Infection

To further study the ubiquitinome changes during EBOV replication, we analyzed the abundance of the ubiquitination machinery in infected cells, as well as linkage-specific polyubiquitin chain abundance by GG remnant. Fold-change analysis of E1 ubiquitin activating enzymes (Fig 2A) and E2 ubiquitin-conjugating enzymes (Fig 2B), showed that in contrast to the ISGylation machinery, the only E1 and E2 significantly changed during WT EBOV infection were UBA6 (a slight increase) and UBE2L3 (a slight decrease). Analysis of E3 ubiquitin ligases showed an increase in abundance of HECTD3, recently described as a proviral factor for RNA viruses (27), in WT EBOV-infected cells, whereas TRIM3 and TRIM32 levels were reduced with both viruses at early and late times post infection, respectively (Fig 2C). Importantly, the overall abundance of specific polyubiquitin chain linkages showed dynamic changes upon infection with both viruses. K29-linked polyubiquitin chain abundance did not significantly change during infection, whereas a significant decrease in K6-, K11-, K27-, K33- and K48-linkages was observed with WT EBOV (Fig 2D). In contrast, K63-linked polyubiquitin chain abundance was significantly increased with both viruses (Fig 2D). Immunoblot analysis of WT EBOV-infected A549 cells further extending these findings to a second, lung-derived cell line, and validating the changes in the overall levels of K48- and K63-linked polyubiquitinated proteins (Figure 2E). This suggests that EBOV infection reprograms the cellular ubiquitinome during infection, biased towards K63-linked polyubiquitin chains, which may provide a more permissive cellular environment for virus replication.

**Figure 2.**
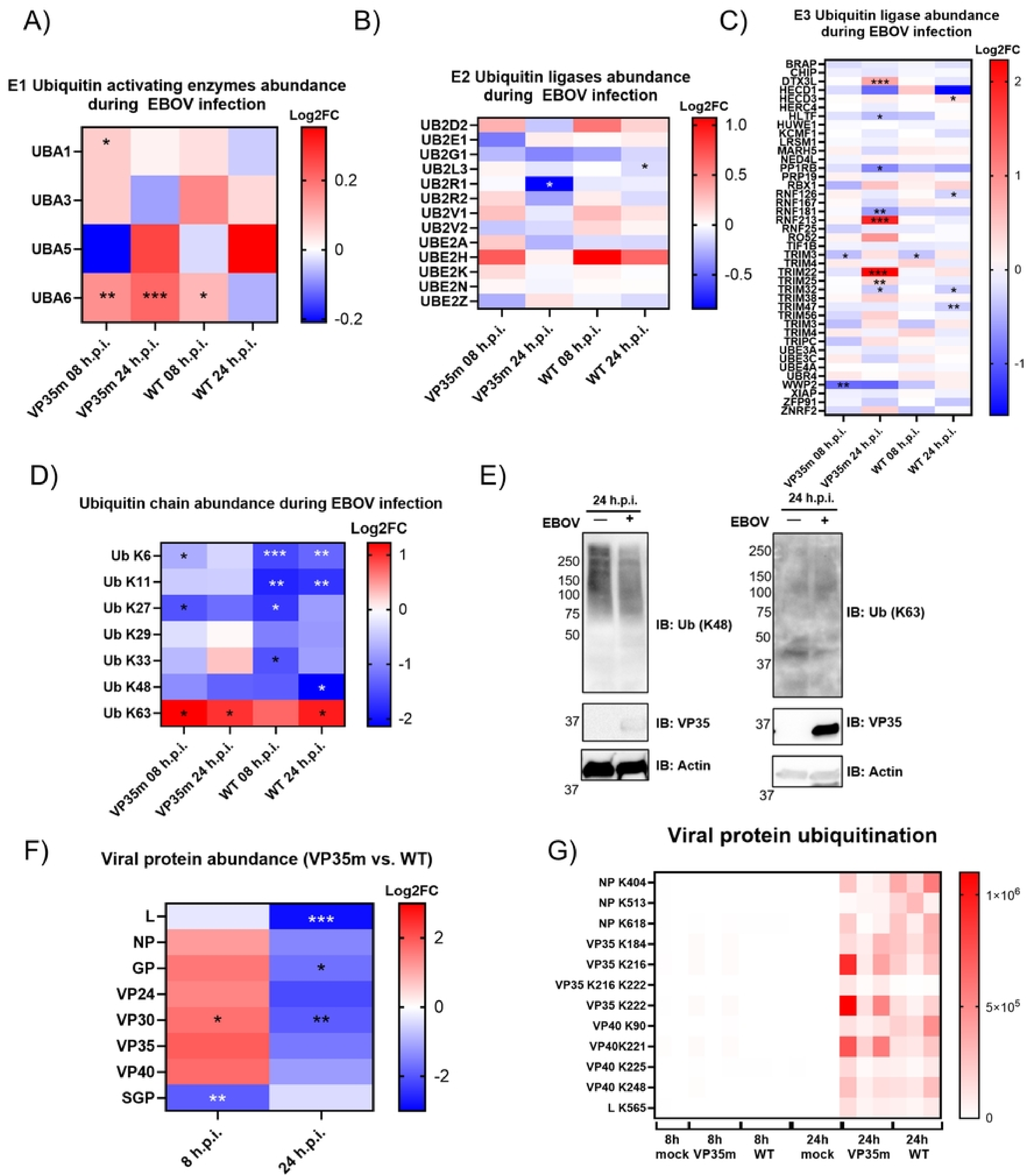
The ubiquitination machinery is modulated during EBOV infection. A-C) Heatmap of Log2-Fold change (Log2FC) of E1 (A), E2 (B) and E3 (C) ubiquitin-ligases during EBOV infection, detected by mass spectrometry. D) Heatmap of polyubiquitin linkage chains (2FC) during EBOV infection. E) A549 cells were infected with EBOV for 24 hours at a MOI of 3 followed by inactivation by lysis with Laemmli. Immunoblot (IB) analysis to detect K48-(left) and K63 (right)-linked polyubiquitin chains. F) Log2-Fold Change heatmap of viral protein abundance comparing EBOV/VP35m vs. WT at 8 and 24 h.p.i. G) Heatmap of viral protein ubiquitination of EBOV WT and EBOV/VP35m infected cells at 8 and 24 h.p.i.

### Ubiquitination of Viral Proteins

Since ubiquitination of viral proteins could affect their function in the replication cycle, as we recently reported for ubiquitination of VP35 (14), we examined whether viral proteins undergo ubiquitination during infection. Analysis of EBOV viral proteins in RPTEC cells showed a slight increase in VP30 abundance and a reduction in soluble GP (sGP) in EBOV/VP35m infected cells when compared to WT virus at 8 h.p.i. At 24 h.p.i., the levels of L, GP and VP30 were significantly reduced in EBOV/VP35m-infected cells as compared to WT EBOV (Fig. 2F), which is consistent with reduced replication due to increased ISGs and enhanced antiviral response. This is also consistent with previous reports that EBOV/VP35m replicates less efficiently than its WT counterpart (21). Viral protein ubiquitination at 8 h.p.i. was low (Fig. 2G), with an increased GG signal at 24 h.p.i. in NP, L, VP35 and VP40.

Notably, VP35 showed increased ubiquitination at K184, K216 and K222, and VP40 at K90, K221, K225 and K248. While previous reports have proposed ubiquitination on VP40 (11, 28, 29), the specific residues have not been reported. Moreover, NP K513 and VP40 K90 presented augmented ubiquitination when compared to the EBOV/VP35m (Fig. 2G). Together, these results suggest that ubiquitination of EBOV proteins can only be detected by MS at later time points, either because of sensitivity or accumulation of viral proteins, and that viral protein ubiquitination differs between WT EBOV and EBOV/VP35m viruses.

### Ubiquitination of Endocytic and SNARE-Mediated Trafficking Pathways

To gain further insights into the potential functional relevance of host ubiquitination changes during EBOV infection, ontology enrichment analysis was performed. Pathway analysis showed enrichment of ubiquitinated proteins associated with endocytosis and SNARE-mediated vesicle transport during EBOV replication (Fig. 3A). These pathways have previously been reported to play important roles in both viral replication (30, 31) and immune responses (32, 33).

**Figure 3.**
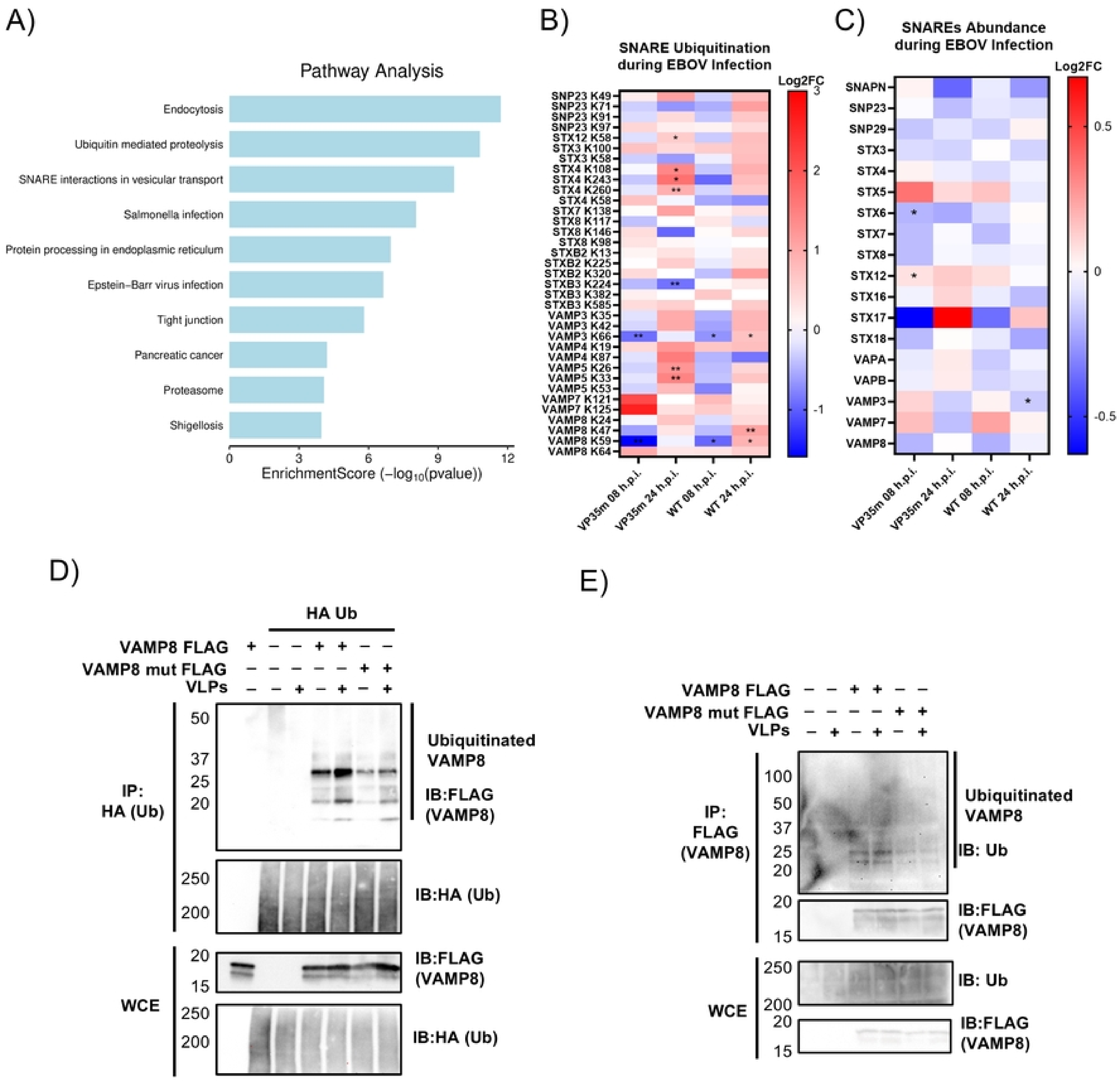
**VAMP8 is ubiquitinated during EBOV infection**. A) Pathway enrichment analysis with clusterProfiler (74) of ubiquitination changes of EBOV infected RPTEC cells with WT EBOV at 24 hours. Log2-Fold Change (Log2FC) heatmap of SNARE protein ubiquitination (B) and abundance (C) during EBOV infection, detected by mass spectrometry. D) HEK293T cells were transfected with HA-Ub and VAMP8-FLAG or VAMP8 mut-FLAG, followed by incubation with or without VLPs for 24 hours. Cells were lysed for immunoprecipitation (IP) using anti-HA beads to determine VAMP8 WT and mutant ubiquitination levels. E) HEK293T cells were transfected with VAMP8-FLAG or VAMP8 mut-FLAG, followed by incubation with or without VLPs for 24 hours. Cells were lysed for immunoprecipitation (IP) using anti-FLAG beads to determine endogenous levels of ubiquitin associated with VAMP8 WT or mutant.

Given that SNARE-mediated vesicular trafficking has been reported as a pathway associated with viral infection (34), we explored SNARE ubiquitination and abundance during EBOV infection. We found significant changes in ubiquitination of several SNARE proteins in infected RPTECs (Fig. 3B), which did not appear to be associated with changes in their protein abundance (Fig. 3C), suggesting that their activity, rather than their levels, is modulated during viral infection. Among these SNAREs, VAMP8 plays a role in innate immune response by enhancing IFN-I signaling and interacts with the E3-ubiquitin ligase TRIM6 (35). VAMP8 is also known to localize to the plasma membrane and lysosomes (36), is involved in autophagosome-lysosome fusion through its interaction with SNAP29 and Syntaxin17 (STX17) (37), and is involved in platelet activation and mucin secretion by lung goblet cells (38, 39). Because of these described functions, ubiquitination of VAMP8 could modulate proviral and/or antiviral functions via IFN-I signaling or autophagy during EBOV infection. Our MS analysis identified ubiquitination of VAMP8 on lysine residues K47 and K59, and this ubiquitination was increased upon infection with WT EBOV (Fig. 3B). Since VAMP8 protein abundance does not significantly change during infection (Fig 3C), we hypothesized that VAMP8 ubiquitination modulates its activity via non-degradative mechanisms.

### VAMP8 ubiquitination plays a role in EBOV replication

To validate that VAMP8 is ubiquitinated during EBOV infection, we first generated an expression vector encoding VAMP8 with both mutations K47R and K59R (VAMP8 mut), which lack ubiquitination on these residues. To test the function of VAMP8 ubiquitination during viral infection, we used an EBOV transcription-replication competent Virus-Like Particles (trVLPs) system to mimic EBOV infection in BSL2 conditions (40). We first used this system to infect cells without transfected plasmids that encode for viral proteins to test whether VLP treatment would trigger ubiquitination on VAMP8 without the need of viral transcription/replication. Co-immunoprecipitation (coIP) assays in the presence of HA-tagged Ub and VAMP8 showed that treatment with the VLPs was sufficient to enhance ubiquitination of WT VAMP8, which is evident by the appearance of high molecular weight bands corresponding to VAMP8 (Fig. 3D). In contrast, the VAMP8 mut showed reduced ubiquitination in these conditions. This suggests that trVLP entry and/or early events after entry are sufficient to trigger VAMP8 ubiquitination. In addition, although these mutations did not completely abolish ubiquitination on VAMP8, suggesting that additional residues are also ubiquitinated, the reduced ubiquitination validates the MS analysis under VLP infection conditions. Reduced endogenous ubiquitination was also observed on the VAMP8 mut upon trVLP infection in the presence of transfected viral plasmids (p1), which resemble active viral transcription/replication (Fig 3E). Together these results indicate that VAMP8 is ubiquitinated at K59 and/or K47 upon EBOV infection and during trVLP replication.

To determine the importance of endogenous VAMP8 on EBOV replication, we analyzed trVLP replication in cells previously transfected with either non-targeting siRNA control (siNT) or VAMP8 siRNA (siVAMP8). We found no significant differences in trVLP replication in siVAMP8-treated cells as compared to the siNT control (Fig. 4A). However, ectopic expression of VAMP8 WT significantly increased trVLP replication as compared to vector control and VAMP8 mut further significantly enhanced these effects (Fig. 4B). Together these results suggest that VAMP8 plays a proviral role when residues K47 and K59 lack ubiquitination. Similar results were observed when the trVLP P0 plasmids were transfected, without incubation with VLPs, which is a measure of viral transcription/replication bypassing entry (Fig. 4C). Altogether these results suggest that non-ubiquitinated VAMP8 has a proviral role during EBOV replication (after viral entry), and ubiquitination on VAMP8 K47/K59 can occur at early stages of viral entry, before viral RNA replication begins.

**Figure 4.**
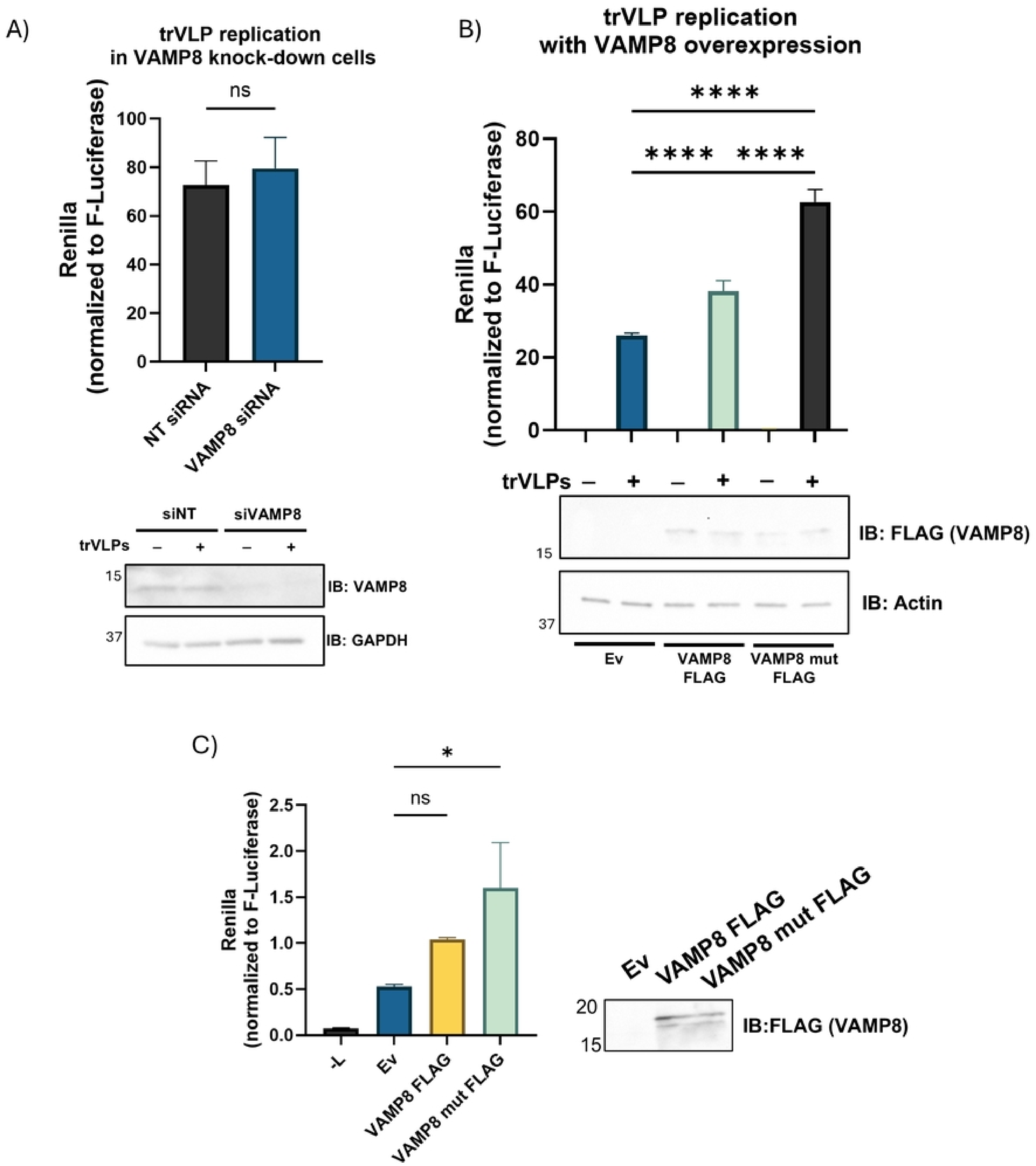
**VAMP8 ubiquitination plays a role in EBOV trVLP replication**. A) trVLP infection in VAMP8 knockdown cells. HEK293T cells (n=3) were treated with non-targeting (NT) or VAMP8-targeting siRNA for 24 hours, followed by transfection with NP, VP30, VP35, L, Firefly Luciferase and TIM1 (P1 plasmids) for 24 hours and incubated with or without trVLPs for an additional 24 hours. Protein was extracted for luciferase/renilla reporter assay. B) HEK293T cells (n=3) were transfected with the trVLP plasmids, VAMP8 WT or mutant or EV, for 24 hours, followed by incubating with or without trVLPs for an additional 24 hours. trVLP infection was measured by luciferase activity. 10% of total protein extract was run for immunoblotting as control for VAMP8 WT or mut expression levels. C) HEK293T cells (n=3) were transfected with Firefly luciferase, the trVLP p0 plasmids, and either empty vector or VAMP8 WT or mut plasmid for 48 hours. Cells were lysed for luciferase assay. 10% of protein extract was used for immunoblotting to ensure VAMP8 WT and mut expression.

### VAMP8 ubiquitination plays a role in IFN-I signaling

Our data suggest that lack of ubiquitination on VAMP8 K47/K59 plays a proviral role. Therefore, since we previously reported that VAMP8 can promote IFN-I signaling (35), we then questioned whether increased ubiquitination on VAMP8 modulates its antiviral activity, via enhancement of the IFN-I response. To test this hypothesis, we first determined whether VAMP8 ubiquitination is itself regulated by IFN-I. CoIP analysis showed an increase in endogenous ubiquitination on WT VAMP8 but not on the VAMP8 mut, upon IFN-I treatment (Fig. 5A), suggesting that IFN-I signaling promotes VAMP8 ubiquitination. To determine whether VAMP8 ubiquitination regulates IFN-I signaling, we performed an ISRE-luciferase reporter assay in cells ectopically expressing VAMP8 and treated with IFNβ for 24h. Consistent with our previous reports (35), VAMP8 WT significantly increased IFN-induced luciferase reporter activity as compared to the vector control (Fig 5B). In contrast, the VAMP8 mutant did not increase IFN responsiveness (Fig 5B), suggesting that VAMP8 ubiquitination plays a role in its capacity to increase the IFN-I response.

**Figure 5.**
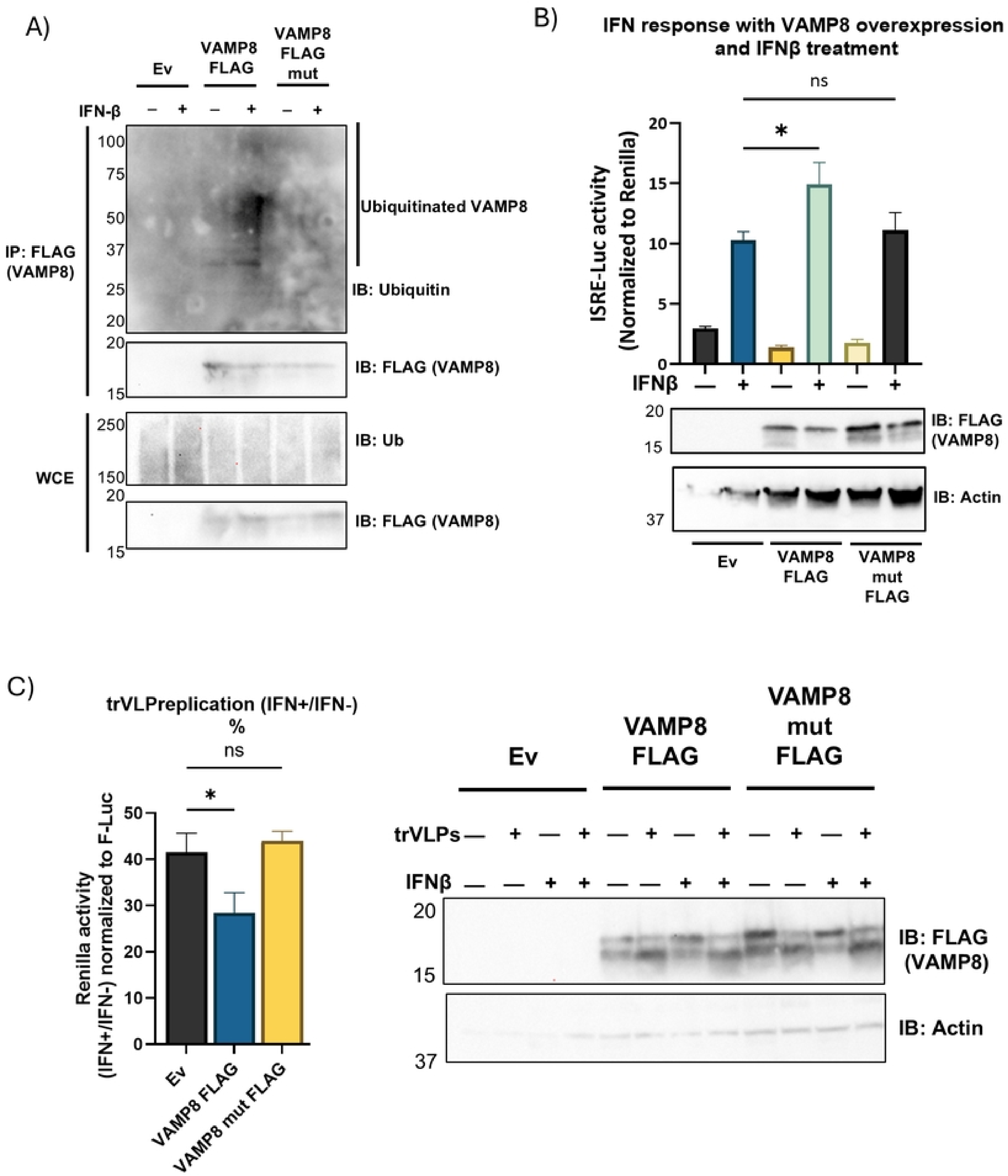
VAMP8 ubiquitination plays a role in IFN signaling. A) HEK293T cells transfected with Empty vector (Ev), VAMP8 FLAG or VAMP8 mut FLAG for 24 hours, followed by incubation with 500 units/mL of IFNβ for 24 hours. Whole cell extracts (WCE) were used for FLAG immunoprecipitation with anti-FLAG beads. Endogenous ubiquitin associated with VAMP8 was detected by immunoblot (IB). B) ISRE-Luciferase reporter assay. HEK293T cells (n=3) were transfected with ISRE-luciferase reporter plasmids and either Empty vector or VAMP8 WT or mutant for 24 hours, followed by treatment with 500 units/mL of IFNβ for 24 hours. Cells were lysed and processed for luciferase reporter assay. 10% of total protein extract was used for immunoblotting to measure VAMP8 FLAG expression levels. C) HEK293T cells (n=3) were transfected with trVLP plasmids and either empty vector or VAMP8 WT or mutant for 24 hours, followed by IFNβ treatment. cells were then infected with trVLPs for 24 hours, followed by luciferase reporter assay and immunoblotting.

We then asked whether ubiquitination of VAMP8 enhances the antiviral activity of IFN-I treatment, using the full trVLP system (transcription/replication competent). Cells were first transfected with EBOV trVLP plasmids together with either empty vector, WT or mut VAMP8 plasmids, followed by IFNβ treatment for 24 hours and then incubated with trVLPs to measure transcription/replication via renilla activity (Fig. 5C). As expected, we found that trVLP reporter activity was reduced when cells were treated with IFNβ. Furthermore, ectopic expression of WT VAMP8 significantly enhanced the antiviral activity of IFN-I, whereas expression of VAMP8 mut did not (Fig. 5C). Together these results suggest that ubiquitination on VAMP8 K47/K59 contributes to the IFN-mediated antiviral response.

### VAMP8 is ubiquitinated by the E3-Ubiquitin ligase TRIM6

We then sought to identify the E3-ubiquitin ligase responsible for VAMP8 ubiquitination. We previously showed that the E3-ligase TRIM6 interacts with VAMP8 and can promote IFN-I signaling (35). However, TRIM6 effects on VAMP8 ubiquitination or the impact of this ubiquitination in VAMP8 function were not determined. As expected from our previous studies, immunofluorescence assay of HeLa cells co-transfected with TRIM6 and VAMP8 demonstrated that TRIM6 colocalizes with VAMP8 in cytoplasmic punctate structures (Fig. 6A). Furthermore, coIP assays confirmed that both WT and mut VAMP8 interact with TRIM6

**Figure 6.**
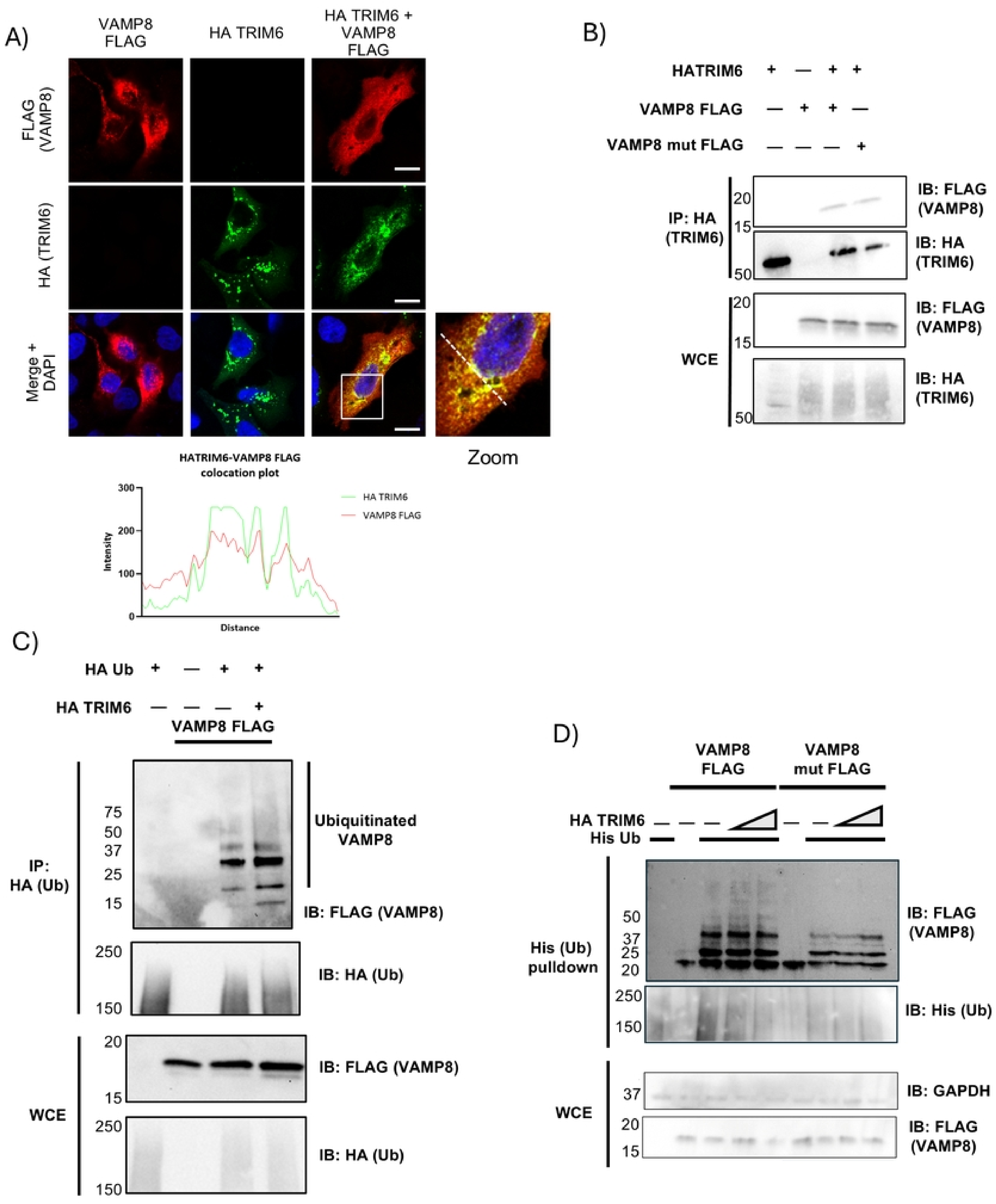
VAMP8 is ubiquitinated by TRIM6. A) HeLa cells were transfected with VAMP8 FLAG, HA TRIM6 or both for 24 hours, followed by confocal microscopy. Cells were stained with anti-FLAG and anti-HA primary antibodies and Alexa Fluor 488 or 555 secondary antibodies. Colocalization profile was determined with ImageJ. Scale bar = 10µM B) HEK293T cells were transfected with HA-TRIM6 and WT or mutant VAMP8-FLAG for 24 hours, followed by HA immunoprecipitation, to determine HA TRIM6 interaction with WT and mutant VAMP8 FLAG. C) HEK293T cells were transfected with VAMP8-FLAG in presence or absence of HA-Ub and TRIM6 followed by anti-HA immunoprecipitation. D) HEK293T cells were transfected with VAMP8-FLAG or VAMP8 mut-FLAG together with His-Ub and HA-TRIM6 for 24 hours. Cells were lysed for His-pulldown with Ni-Agarose beads following urea-denaturing protocol and immunoblotting.

(Fig. 6B). To determine if VAMP8 is ubiquitinated by TRIM6, we performed an HA-Ub pulldown assay of cells transfected with VAMP8. We found that TRIM6 overexpression increased the higher molecular weight forms of VAMP8 in the HA-pulldown fraction (Fig. 6C), suggesting that TRIM6 ubiquitinates VAMP8. A denaturing His-tagged ubiquitin pulldown assay showed that TRIM6 expression enhances ubiquitination of WT VAMP8 but not the VAMP8 mut (Fig. 6D), further supporting a role of TRIM6 in covalent ubiquitination of VAMP8 on K47/K59. Together these results suggest that VAMP8 not only interacts with TRIM6 but is a target of this E3 ubiquitin ligase in its K47 and K59 residues.

### EBOV VP35 interacts with VAMP8 reducing its ubiquitination levels

We previously reported that VP35, which plays a critical role as cofactor of the viral polymerase L, as well as a major antagonist of the innate immune response, interacts with TRIM6. Since TRIM6 also interacts with VAMP8, we asked whether TRIM6, VAMP8 and VP35 form a complex. Confocal microscopy assays of HeLa cells ectopically expressing VP35 and VAMP8 showed that these proteins colocalize in cytoplasmic punctate bodies (Fig. 7A, left panel), suggesting that VAMP8 and VP35 interact. In support of this, CoIP assays showed that VP35 coimmunoprecipitates with both WT and VAMP8 mut proteins (Fig. 7B), suggesting that VP35 interacts with VAMP8 independently of its ubiquitination status. Furthermore, VP35 and TRIM6 together also coimmunoprecipitated with VAMP8 (Fig. 7C), suggesting that these proteins can form a complex. Since VP35 and NP are both required for viral replication and are components of replication structures (41), we tested whether VAMP8 also interacts with NP, by confocal microscopy and coIP assays. We found that there is a discrete colocalization between the two proteins when they are co-transfected (Figure 7A, right panel) and that NP coimmunoprecipitates with both WT and mut VAMP8 (Fig. 7D), suggesting that VAMP8 and NP interact with each other.

**Figure 7.**
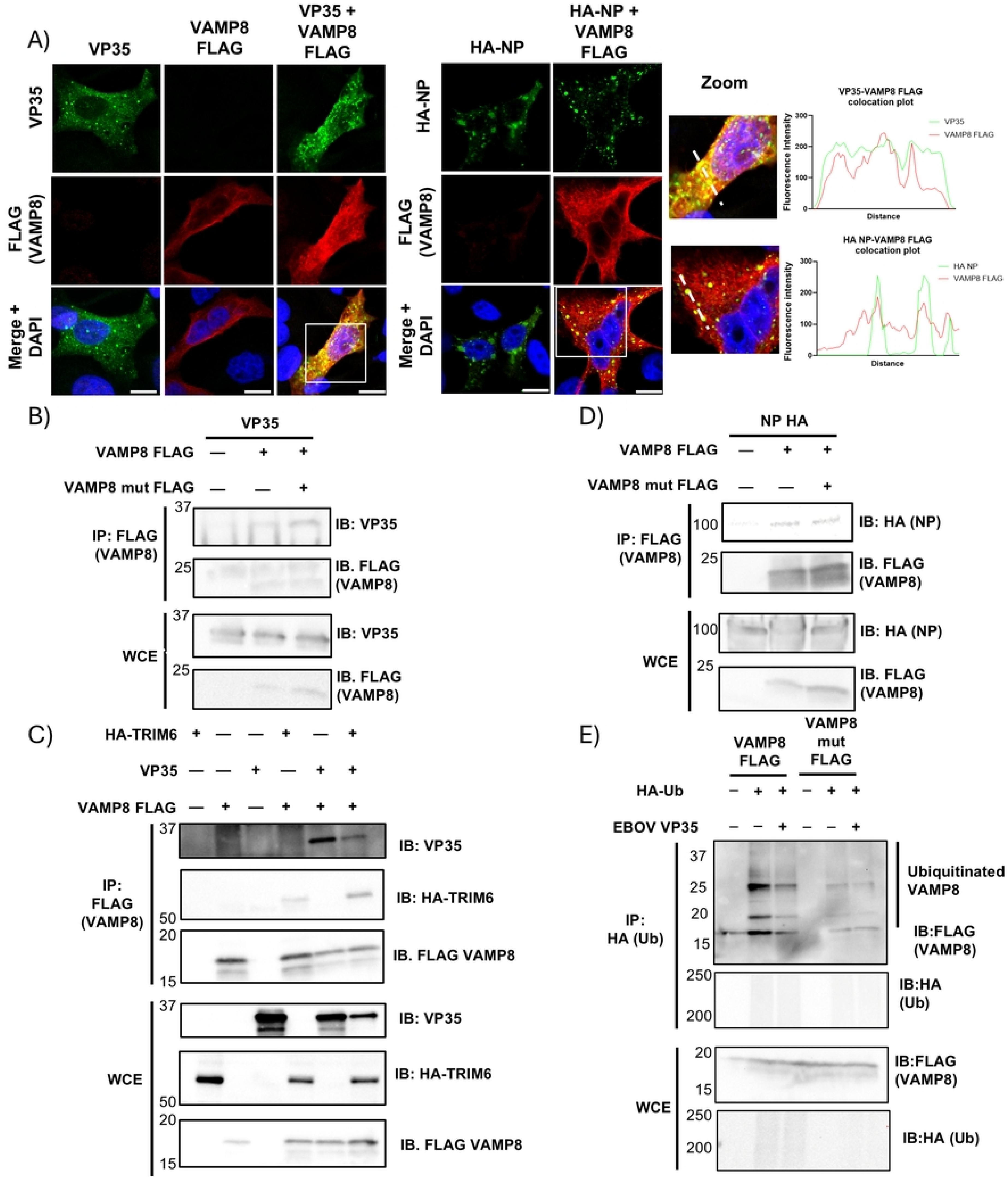
EBOV VP35 reduces VAMP8 ubiquitination levels. A) HeLa cells were transfected with EBOV VP35, VAMP8 WT-FLAG alone or in combination (left panel) or NP and NP + VAMP8 (right panel). Cells were stained for confocal microscopy. Colocalization profile plots were determined by ImageJ. Scale bar = 10µM. B) HEK293T cells were transfected with VP35 plasmid together with Empty Vector, VAMP8-FLAG or VAMP8 mut-FLAG for 24 hours followed by FLAG immunoprecipitation and immunoblotting to determine VP35 - VAMP8 interaction. C) HEK293T cells were transfected with HA-TRIM6, VAMP8 or VP35, followed by FLAG immunoprecipitation to test for complex interactions. D) HEK293T cells were transfected with NP-HA plasmid together with Empty Vector, VAMP8-FLAG or VAMP8 mut-FLAG for 24 hours followed by anti-FLAG immunoprecipitation and immunoblotting to determine NP - VAMP8 interaction. E) HEK293T cells were transfected with VAMP8 FLAG alone, VAMP8 FLAG or VAMP8 mut FLAG together with HA-Ub +/-EBOV-VP35. WCE were used for HA immunoprecipitation to detect VAMP8 ubiquitination levels in the presence or absence of VP35.

We then determine whether VP35 affects VAMP8 ubiquitination state. HA-Ub pulldown of cells co-expressing WT or mut VAMP8 FLAG and EBOV VP35 showed that the presence of VP35 reduced VAMP8 ubiquitination almost to the levels of the VAMP8 mut (Figure 7E). In contrast, the presence of VP35 did not further reduce ubiquitination of VAMP8 mut, suggesting that VP35 blocks ubiquitination specifically on the residues K47/K59 of VAMP8.

Together, these results show that VAMP8 interacts with VP35 and NP viral proteins, and VP35 has an impact in VAMP8 ubiquitination, providing preliminary evidence that VAMP8 may be present in viral replication compartments regulating viral replication. Since we showed that non-ubiquitinated VAMP8 can increase trVLP replication, these results also suggest that the reduction in VAMP8 ubiquitination mediated by VP35 could result in enhanced viral replication.

### EBOV trVLP system has an impact in autophagic flux

Previous reports have determined the importance of autophagy key components, including LC3B, in the EBOV replication cycle (42), and autophagic flux could be increased during virus replication. Because VAMP8 is a protein involved in late stages of the autophagy pathway, we aimed to determine if its proviral role is associated with an increase of autophagic flux during EBOV trVLP replication. To this end, we used an assay that can differentiate between autophagosomes and autolysosomes by quantifying LC3B-GFP-mCherry colocalization puncta (43). LC3B is a key protein of autophagosomes that is lipidated (LC3B II) and when fused to lysosomes is degraded in an acidic microenvironment, and therefore, expression of LC3B-GFP-mCherry can differentiate between autophagosomes and autolysosomes due to the GFP labile nature in acidic media (Fig. 8A).

**Figure 8.**
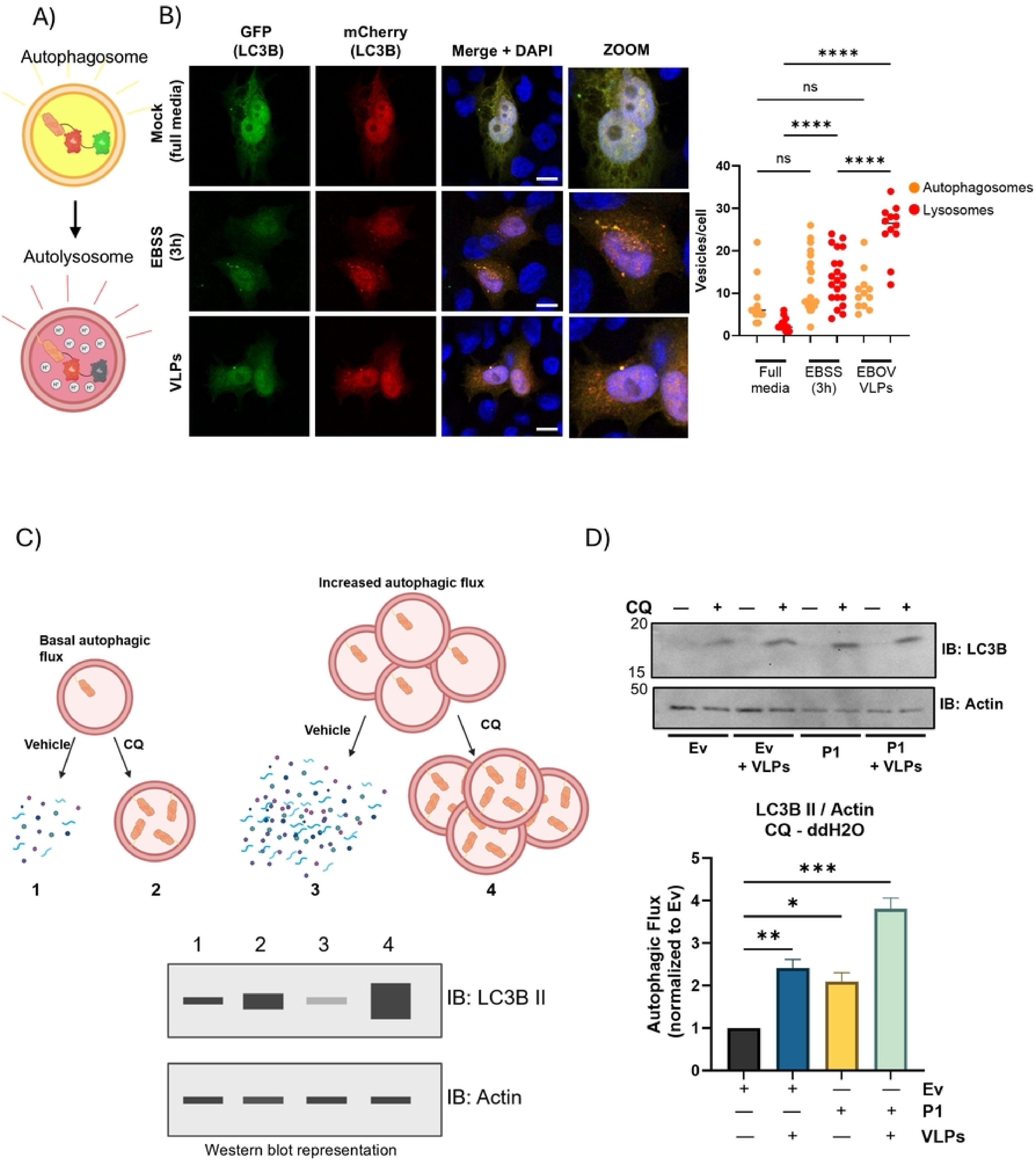
EBOV trVLP incubation increases autophagic flux. A) Diagram of autophagosome and lysosome detection by FUW mCherry GFP LC3 expression. Transfected cells under control and experimental conditions were processed for confocal microscopy to determine mCherry and GFP-mCherry colocalization foci numbers. Due to its pH sensitivity, GFP protein loses its fluorescence when autophagosomes are fused with lysosomes, whereas mCherry signal remains intact under low pH conditions. B) HeLa cells were transfected with FUW mCherry-GFP-LC3 plasmid for 24 hours followed by incubation with Ev or VLPs for 24 hours, or EBSS treatment for 3 hours. Cells were fixed and processed for confocal microscopy (left panel) and quantification of autophagosome and lysosomes per cell was determined (right). Scale bar = 10µM. C) Diagram of autophagy flux determination by LC3BII measurement by immunoblot in cells undergoing different autophagic rates treated with (2 and 4) or without (1 and 3) Chloroquine (CQ). D) HEK293T cells were transfected with Empty Vector or EBOV trVLP plasmids followed by incubation with full media, full media + CQ 50µM, trVLPs +/-CQ 50µM for 24 hours. Cells were lysed for immunoblot (upper panel) to determine levels of LC3B II and calculate autophagic flux. Statistical analysis of 3 separate experiments is shown (lower panel) and immunoblot shows a representative experiment (top panel).

We first compared the autophagic flux between cells treated with trVLPs and mock-treated conditions. We quantified formation of lysosomes and autophagosomes, by confocal microscopy. The effects were compared in the presence of either full media or EBSS (a known autophagy flux enhancer) or EBOV trVLPs treatment. We found that when HeLa cells expressing LC3B are treated with either EBSS or trVLPs, there is an increase in autolysosomes marked by mCherry signal (Fig. 8B, left panel. Right panel shows quantification), suggesting that there is an increase in autophagic flux upon incubation with trVLPs alone.

To confirm these results, we measured autophagy flux using Chloroquine (CQ) treatment, a known inhibitor of lysosome acidification that blocks autophagosome-lysosome fusion (44) and results in accumulation of LC3B II (43, 45). Comparing LC3B II levels in presence or absence of CQ allows us to determine autophagic flux changes between conditions (Fig. 8C). Consistent with the results shown in Fig 8B, cells transfected with empty vector and treated with trVLPs showed an increase in LC3B II abundance (Fig. 8D), confirming that there is an increase in autophagic flux by trVLP incubation alone. Moreover, the transfection of P1 plasmids without VLP as well as treatment with transcription/replication competent VLP also increased autophagic flux (Fig 8D, bottom panel shows quantification). Together, these results suggest that the EBOV trVLP system increases autophagy rate in infected cells.

### VAMP8 ubiquitination plays a role in autophagy

The fusion between lysosomes and autophagosomes mediated by VAMP8 is its most characterized function described to date. Recent reports point out the importance of VAMP8 phosphorylation as a posttranslational modification that modulates autophagosome–lysosome fusion (46, 47), but the impact of VAMP8 ubiquitination in this process is still unclear.

To assess the impact of VAMP8 ubiquitination on autophagic flux, we measured LC3B-II levels in cells transfected with WT or ubiquitination-deficient VAMP8 mut under full medium or EBSS treatment (Fig. 9A). Under full medium, neither WT nor mutant VAMP8 overexpression increased autophagic flux; if anything, WT VAMP8 reduced flux below the empty vector control (Fig. 9A, right panel shows quantification). However, when cells were grown in nutrient-restricted conditions with EBSS, LC3B-II levels were higher in VAMP8 mut overexpressing cells, suggesting that non-ubiquitinated VAMP8 enhances autophagic flux, but only under the nutrient restriction conditions that trigger autophagy (Fig. 9A).

**Figure 9.**
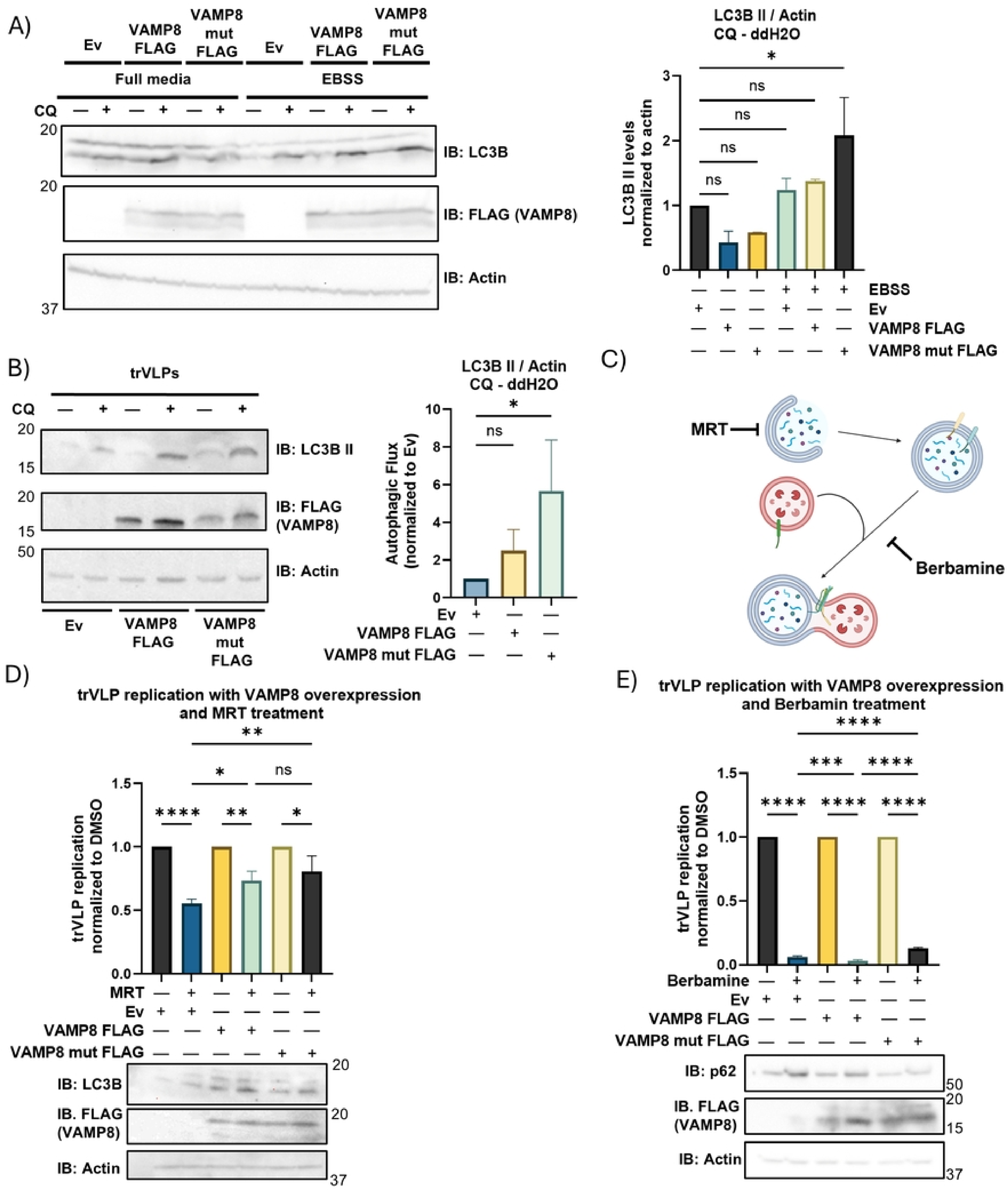
VAMP8 ubiquitination plays a role in autophagy, enhancing EBOV trVLP replication. A) HEK293T cells were transfected with Empty vector, VAMP8 FLAG or VAMP8 mut FLAG for 24 hours. Cells were incubated with full media, full media + Chloroquine (CQ) 50µM, EBSS or EBSS + CQ 50µM for 3 hours. Cells were lysed for immunoblot analysis to calculate autophagic flux via LC3BII levels (left). Autophagic flux of 3 separate experiments was determined for statistical analysis (right). B) HEK293T cells were transfected with Empty Vector or trVLP plasmids for 24 hours followed by incubation with trVLPs +/-50µM CQ for 24 hours. Cell lysates were used for immunoblotting to calculate autophagic flux through LC3BII levels (left). Autophagic flux of 3 separate experiments was determined and graphed for statistical analysis (right). C) Diagram of autophagosome formation and lysosome fusion and stages at which MRT and Berbamine inhibit the pathway. Autosome formation is blocked by MRTs inhibition of ULK1/2 kinases, whereas berbamine blocks lysosome-autophagosome fusion by indirectly inhibiting the formation of SNAP29 (yellow)-VAMP8 (green), and STX17 (blue) complex. D) HEK293T cells (n=3) were transfected with trVLP plasmids and either Empty Vector, VAMP8 FLAG or VAMP8 mut FLAG for 24 hours, followed by incubated with trVLPs, +/-MRT (1µM), for 24 hours. Cells lysates were used for analysis of trVLP replication by Renilla Luciferase Activity. Immunoblots to detect LC3B and VAMP8 FLAG expression levels as control is shown. E) HEK293T cells (n=3) were transfected with trVLP plasmids with either Empty Vector, VAMP8 FLAG or VAMP8 mut FLAG, followed by incubation with trVLPs. At 1 hour post-infection, DMSO or Berbamine was added (15µM), for 24 hours before lysis for luciferase activity and immunoblot analysis.

Given the increase in autophagic flux in cells expressing mutant VAMP8 under EBSS, and that trVLP replication also results in higher autophagy pathway activity (Fig. 8), we determined the impact of VAMP8 WT and mut on autophagic flux in cells undergoing trVLP replication (Fig. 9B). Autophagic flux trended higher with VAMP8 WT and was significantly higher with VAMP8 mut relative to empty vector, although the difference between WT and mut did not reach significance (Fig. 9B). These results indicate that overexpression of VAMP8, and more so of its ubiquitination-deficient form, increases autophagic flux in the context of trVLP replication.

To test whether an intact autophagy pathway is required for trVLP replication, we treated cells with the ULK1/ULK2 inhibitor MRT, which blocks autophagy at initiation (48) and therefore acts upstream of the VAMP8-dependent fusion step (Fig. 9C). MRT inhibitor reduced replication in the three conditions (Fig. 9D), suggesting that autophagy is necessary for efficient trVLP replication. The inhibition was greatest in empty vector cells and progressively smaller in cells overexpressing VAMP8 WT or mut (Fig. 9D), indicating that increased fusion capacity downstream partially compensates for a block at initiation. Consistent with this, LC3B-II accumulated upon MRT treatment (Fig. 9D), as expected for the stalled early autophagosomal structures that form when ULK1 is inhibited, and this accumulation was smallest in the VAMP8-overexpressing cells that also retained the most replication.

VAMP8 interaction with SNAP29 and STX17 is the key process that mediates autophagosome–lysosome fusion (49). Berbamine has been reported to block this step indirectly, by upregulating BNIP3, which binds SNAP29 and thereby prevents the SNAP29–VAMP8 interaction (50). Unlike MRT, it therefore acts at the step in which VAMP8 participates (Fig. 9C). We determined trVLP replication with WT or mut VAMP8 overexpression in the presence of berbamine, added 1 h after VLP incubation (Fig. 9E). While berbamine treatment reduced trVLP replication in all conditions, VAMP8 WT overexpression reduced replication more effectively as compared to empty vector or the VAMP8mut (Fig. 9E). Moreover, the levels of p62, a known protein indicator of autophagy, accumulated to higher levels in the presence of berbamine under all conditions, however to lesser degree with the VAMP8 mut, strengthening the hypothesis that VAMP8 mut increases autophagic flux greater than VAMP8 WT, and that this is why berbamine is less effective at inhibiting trVLP replication.

All together, these results suggest that VAMP8 overexpression increases autophagic flux during trVLP replication, with VAMP8 mut being more effective due to its lack of ubiquitination and thus explaining its greater trVLP-enhancing capabilities.

### VAMP8-SNAP29 interaction is modulated by VAMP8 ubiquitination

VAMP8 forms a complex with SNAP29 and STX17 for lysosome-autophagosome fusion, and after membrane fusion the complex is dissociated for SNARE protein recycling. X-Ray diffraction analysis has shown that SNAP29 and VAMP8 complex have direct contact through VAMP8 K47 residue (37). We next asked whether VAMP8 mut and WT bind differentially to SNAP29, which could explain their differences in autophagic flux. Confocal microscopy assays show that VAMP8 and SNAP29 colocalize under full media conditions, with no difference between WT and VAMP8 mut (Fig 10A). When cells are treated with EBSS for three hours, reduced colocalization between VAMP8 and SNAP29 was observed (Fig 10A, and quantification shown in the right panel). CoIP assays also show reduced binding between VAMP8 and SNAP29, whereas VAMP8 mut remains associated with SNAP29 (Fig 10B), suggesting a sustained increased autophagic flux, consistent with the results described above. Analysis of VAMP8 ubiquitination in cells grown in full media of EBSS conditions show that cells growing under nutrient restriction conditions have an increase in VAMP8 ubiquitination more noticeable after 3 hours, whereas the VAMP8 mut did not show increased ubiquitination in the same conditions (Fig. 10C), further supporting an association between lack of VAMP8 ubiquitination and autophagy. To determine if VAMP8 ubiquitination has a role in SNAP29-VAMP8 complex formation, we performed a coIP assay in cells exposed to an increasing dose of berbamine. We found that there is a slight reduction in binding between VAMP8 WT and SNAP29 in berbamine-treated cells, whereas the VAMP8 mutant maintained binding to SNAP29 under the same conditions (Fig. 10D). Together these results suggest that ubiquitination on VAMP8 reduces its binding with SNAP29.

**Figure 10.**
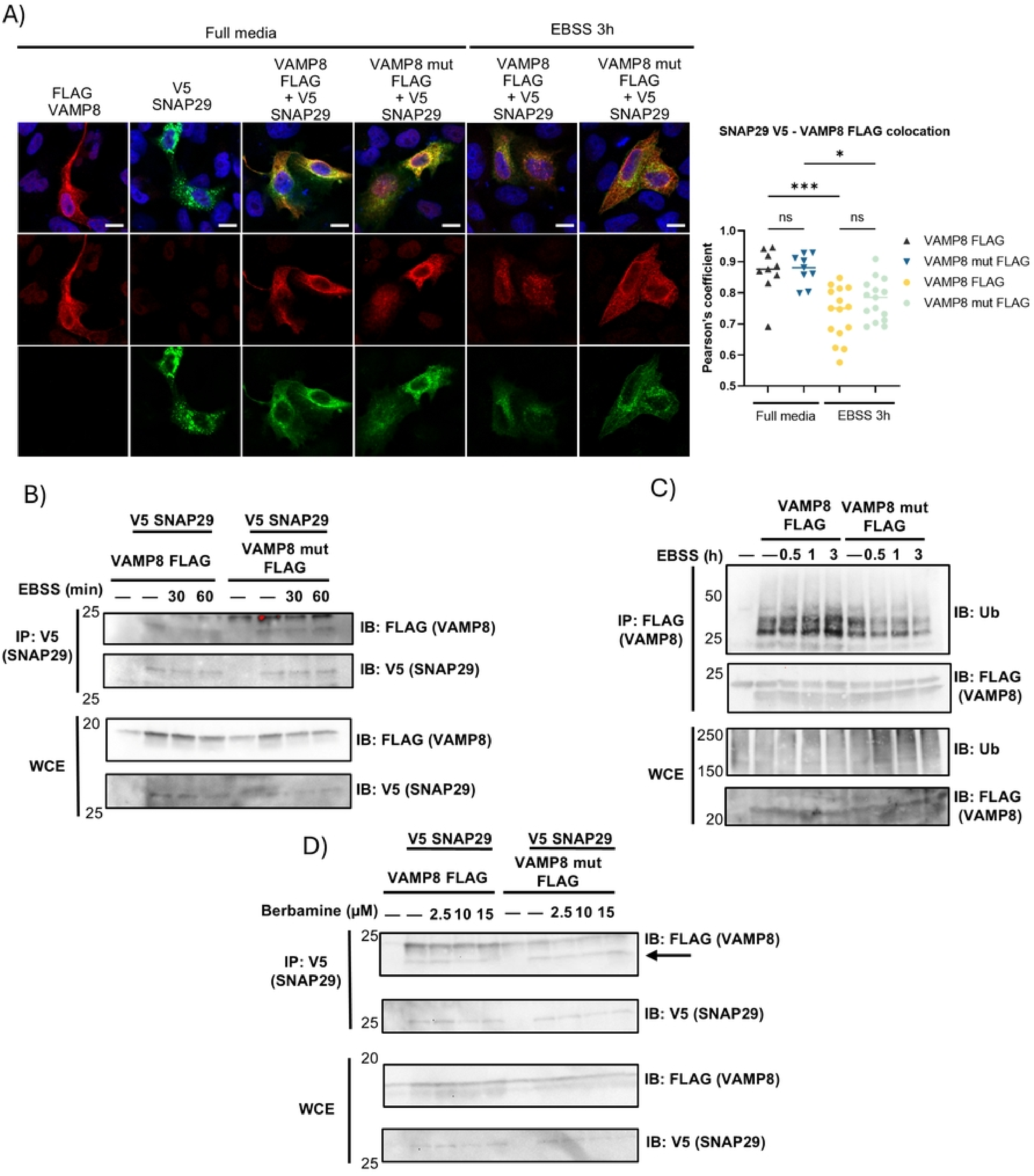
VAMP8 mutant binds differentially to SNAP29. A) HeLa cells were transfected with VAMP8 WT or mutant, SNAP29 or both, for 48 hours. Media was changed for either fresh full media or EBSS for 3h and cells were processed for confocal microscopy. (left panel). Scale bar = 10µM. V5-FLAG co-localization coefficient of individual cells was calculated and plotted for statistical analysis (right panel). B) HEK293T cells were transfected with V5 SNAP29, WT/mut VAMP8 FLAG or both plasmids for 48 hours before EBSS treatment for the indicated times. WCE were used for V5 immunoprecipitation. C) HEK293T cells were transfected with WT or mut VAMP8 flag for 24 hours, followed by EBSS treatment for the indicated times. Cells were lysed for FLAG immunoprecipitation, followed by immunoblot (IB). D) HEK293T cells were transfected with either VAMP8 FLAG or VAMP8 FLAG + V5 SNAP29. 24 hours after transfection cells were treated for 16 hours with Berbamine at the indicated concentrations. Cells were lysed for V5 immunoprecipitation and analysis by IB.

### VAMP8 ubiquitination is modulated in multiple tissues *in vivo* and during the replication of other RNA viruses

To further validate that ubiquitination of VAMP8 is modulated in a physiological setting and during infectious EBOV replication, we examined the ubiquitinome in infected non-human primates (NHPs). Macaques are known to be susceptible to EBOV infection and show a similar disease and tissue tropism observed in humans (51, 52). MS analysis of Macaque infected tissues at 6 days p.i., showed modulation of VAMPs ubiquitination during EBOV replication (Fig 11A). Fold-Change analysis showed significant reduction in VAMP8 ubiquitination on residues K47, K59 and K64 in liver, lung, kidney and spleen (Fig 11B), indicating that VAMP8 ubiquitination is modulated during EBOV infection in multiple tissues and is not tissue-specific. Since our results suggest that non-ubiquitinated VAMP8 may promote virus replication, this suggests that *in vivo* a loss of VAMP8 ubiquitination may provide a more permissive environment for virus replication in different tissues.

**Figure 11.**
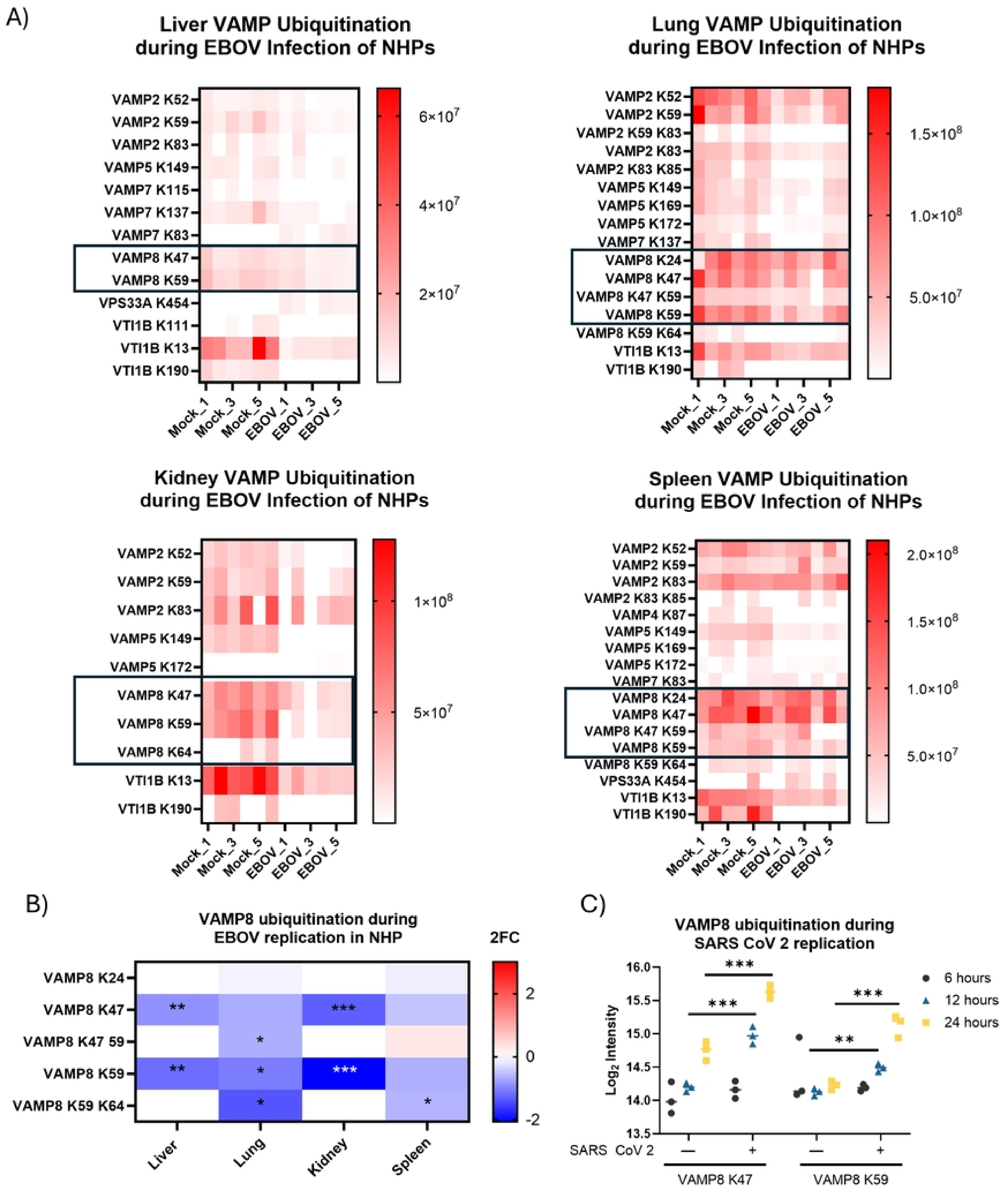
VAMP8 ubiquitination is modulated in different tissues and by different RNA viruses. A) VAMPs ubiquitination heatmap of liver, lung, kidney and spleen tissues derived from cynomolgus macaques (*Macaca fascicularis*) infected with EBOV. B) Log2-Fold Change (Log2FC) of VAMP8 ubiquitination in liver, lung, kidney and spleen during EBOV replication. C) Log 2 intensity of VAMP8 K47 and K59 residues ubiquitination from A549 cells infected with SARS CoV2 for 6, 12 and 24 hours, data retrieved from (53).

Finally, we questioned whether VAMP8 ubiquitination might also be modulated during other viral infections. We searched public databases and reanalyzed published MS data to determine if VAMP8 ubiquitination has also been observed during SARS-CoV-2 infection (53). We found that A549 cells infected with SARS-CoV-2 showed an increase in VAMP8 ubiquitination at K47 and K59 (Fig. 11C), similar to our findings with EBOV-infected RPTEC cells. These results suggest that VAMP8 ubiquitination may be a conserved mechanism modulated during infections with different viruses and could represent a common mechanism to regulate IFN-I responses and/or autophagy during infection.

## Discussion

Viruses that belong to the *Filoviridae* family, and specifically the genus *Orthoebolavirus* remain a concern due to recurrent outbreaks with high mortality rates. Pathogenicity of EBOV is partly due to immune dysregulation and viral antagonism of the early innate immune response during infection. Even though there has been significant progress in the understanding of the mechanisms that cause immune dysregulation and EVD, several aspects of how this virus dysregulates the immune system remain incompletely defined. Here we report the ubiquitination landscape in a primary human relevant cell type, RPTECs, and in an *in vivo* NHP model. We found that differential protein ubiquitination occurs at different times post infection, as well as between WT and mutant viruses. Infection with EBOV/VP35m results in the modification of key factors involved in the IFN-I response, including several ISGs and other proteins that undergo ubiquitination/ISGylation when the IFN pathway is activated (24, 26). The fact that the WT virus does not induce ISG15 adds to the well-known fact that it is effective at antagonizing the IFN-I response to allow efficient virus replication.

The use of an MS approach to determine changes in the ubiquitinome during viral infections is a valuable tool to better understand virus-host interactions (23, 53). This approach can reveal key cellular factors that modulate immunity and virus replication via this posttranslational modification during the virus replication cycle. However, it is important to point out that this approach requires large amount of protein for enrichment of GG-peptides, complicating analysis in primary cells, which can be difficult to expand. In addition, this approach also requires careful validation, since GG-peptides can also represent ISGylation. We validated that the effects observed with WT EBOV are ubiquitination by using specific HA-ubiquitin pulldowns, which enrich for ubiquitinated proteins. The use of the recombinant EBOV/VP35m allowed us to compare the effects in the presence of higher levels of IFN-I. While we cannot completely rule out that some events observed with the WT virus correspond to ISGylation, the fact that ISG15 is low, and is not upregulated under these conditions, suggest the events observed with WT virus represent mostly ubiquitination.

In this work, we determined changes in ubiquitination of RPTEC cells, as well as tissues from non-human primates, with the goal of identifying important ubiquitination changes during viral replication, allowing the functional study of immune dysregulation. We found that there are abundance changes in the ubiquitination machinery, as E1, E2 and E3 ubiquitin ligases present significant, although discrete changes in early and late replication differentially in EBOV/VP35m and WT viruses. This could contribute to the differences observed in abundance of polyubiquitin chain linkages that have been known to play a role in protein function, localization and half-life. A reduction in K48-linked polyubiquitin chains upon EBOV infection suggests reduced protein degradation via the proteasome or activity of proteasome-related functions and warrants further investigation. It is tempting to speculate that viral infection reduces K48-linkages to avoid viral protein degradation. In contrast, increase of K63-linked polyubiquitin chains, which are associated with signaling and regulation of protein function could point to ubiquitin involvement in virus replication mechanisms. For example, we previously showed that K63-linked polyubiquitin chains can interact with VP35 to promote interactions with NP, enhancing virus replication (15).

We also identified in this study novel ubiquitination sites on different viral proteins, which could have functional relevance. For example, VP40 has been extensively reported to be ubiquitinated but the specific target residues remained unknown. VP40 has been reported to be target of E3 ligases including ITCH, Rsp5, SMURF2 and WWP1, and ubiquitination and SUMOylation have been proposed to have positive roles during virus budding (11, 12, 28, 29, 54–56). ISGylation has also been proposed to compete with ubiquitination and inhibit viral particle egress (57). Our data points at potential ISGylation for VP40 on K221 due to increase detection with EBOV VP35m as compared to the WT virus. Another example is NP, which was proposed to be ubiquitination by TRIM25, promoting IFN-mediated antiviral activity. However the specific target residues on NP were also not identified (58). Our results provide specific lysine residues candidates for ubiquitination, which can explain previous functional observations.

Reduced abundance of K48 chains, TRIM3 and TRIM32 during EBOV replication could suggest new pathways through which the virus antagonizes antiviral responses. TRIM3 is a known regulator of the endosomal RNA sensor TLR3 (59, 60), participating in its location to the early endosomes and then mediating its degradation as a regulatory loop, whereas TRIM32 has been shown to degrade the Influenza A virus polymerase PB1 protein through K48-linked polyubiquitin chains (61) and inhibit Venezuelan equine encephalitis virus at late stages of entry (62). Downregulation of these two proteins in both viruses suggest that IFN may not counteract their degradation, and the mechanisms through which this happens need to be studied. TRIM25 is a known E3 ligase (63) that increases its antiviral activity in the presence of added IFN (58). TRIM25 is also a well-known ISG, and as expected its abundance was increased upon infection with the EBOV/VP35m, suggesting that this feedback loop may enhance TRIM25 antiviral activity against EBOV/VP35m.

Ubiquitination of SNARE proteins, including VAMP8 has been documented before, more commonly for protein turnover through the proteasome-lysosome pathway (64). Although other post-translational modifications, including phosphorylation, have been reported to impact VAMP8 activity (46, 47), the regulation of SNARE activity via ubiquitination is poorly understood. From the SNAREs identified here, only VAMP3 showed both a reduction in abundance as well as increased ubiquitination, suggesting that VAMP3 reduction during WT EBOV replication may be protein degradation.

VAMP8 has been identified as an important factor in the IFN-mediated immune response. Overexpression of VAMP8 was shown to increase JAK1 phosphorylation in a TRIM6-dependent manner (35), but the exact mechanism through which VAMP8 enhances IFN signaling remains unknown. Here we determined the importance of VAMP8 ubiquitination in IFN-I signaling by measuring VAMP8 ubiquitination levels after IFN or EBOV trVLP treatment, as well as cells undergoing EBOV trVLPs replication. We show that VAMP8 ubiquitination is increased upon these treatments, which correlated with an increased IFN-I response. This effect required intact residues K47 and K59 on VAMP8, indicating that ubiquitination of these residues is necessary for enhancing the IFN-I-mediated response, demonstrating ubiquitination as a modulator of VAMP8 activity. We did not observe significant changes in trVLP replication when we silenced VAMP8, which could be explained by VAMP8 potential roles as both a proviral and antiviral factor, or the efficiency of the knockdown. We propose that VAMP8 plays multiple roles during EBOV infection, by either increasing its ubiquitination to enhance the IFN signaling (which can be suppressed by the virus) and at the same time a proviral role that requires non-ubiquitinated VAMP8 (Fig 12). This leads us to propose that VAMP8 ubiquitination at K47 and K59 promotes VAMP8’s antiviral activity. Ubiquitination of VAMP8 at K47 and K59 were also detected in SARS CoV-2 infected cells, suggesting that this modification may be a conserved antiviral response against different viruses. We have previously reported that TRIM6 interacts with VAMP8 and we extended these findings demonstrating that TRIM6 increases VAMP8 ubiquitination on K47 and K59, suggesting that VAMP8 ubiquitination on K47 and K59 enhances IFN-I signaling mediated by TRIM6 protein.

**Figure 12.**
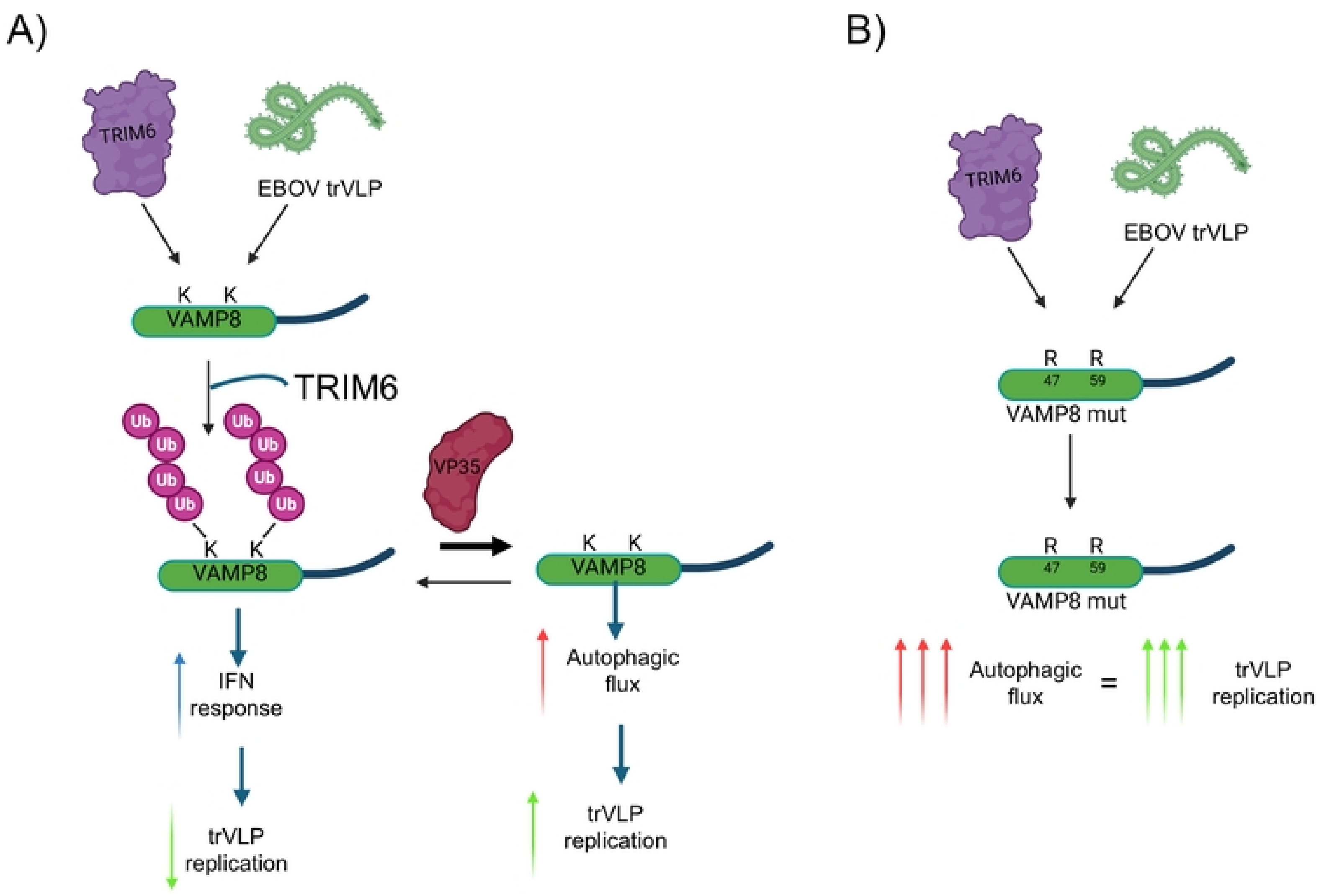
VAMP8-ubiquitination plays a dual role during EBOV replication. A) WT VAMP8 is ubiquitinated upon EBOV infection, which can be mediated by TRIM6. This ubiquitination promotes the antiviral IFN-I response. The non-ubiquitinated form of VAMP8 can play a proviral role by increasing autophagy in EBOV-infected cells. VP35-dependent de-ubiquitination of VAMP8 could play a role in enhancing viral replication. B) VAMP8 mut, which cannot be ubiquitinated on residues K47 and K59, promotes autophagy flux which is associated with increased virus replication.

The VAMP8 mutant overexpression increased autophagic flux only under starvation conditions caused by either EBSS or trVLP treatment. This could be explained by the differential binding observed between SNAP29 and VAMP8 WT or mutant in starvation conditions, since a sustained SNAP29 VAMP8 interaction is observed with the VAMP8 mutant. Blocking this interaction with Berbamine treatment appeared more effective in WT VAMP8, suggesting a more stable binding between mutant VAMP8 and SNAP29. Since the residue K47 on VAMP8 could be in contact with SNAP29, ubiquitination on this residue may explain the stability of this complex. A limitation of this study is that we cannot differentiate whether a single mutation can also have an effect in the binding between these two proteins. Future structural analysis of the SNAP29/STX17/VAMP8 complex in the presence of ubiquitin will be necessary to clarify the role of this PTM in the dynamics of autophagosome-lysosome fusion. We hypothesized that VAMP8 acts as proviral factor only when is not ubiquitinated via its function in autophagy, by increasing autophagic flux. We showed that trVLP infection results in increased LC3B II levels and increased lysosome count marked by LC3B-mCherry foci. Expression of VAMP8 mut results in higher autophagic flux, which correlates with higher trVLP replication, strengthening the hypothesis that the proviral role of VAMP8 is associated with increased autophagy. This is also supported by the fact that at early times post infection, VAMP8 is de-ubiquitinated at both K47 and K59 residues, as shown by MS in both RPTECs and NHP tissues, suggesting that VAMP8 may contribute to the autophagic machinery aiding in viral entry, as reported by Shtanko *et al.* (42).

Previous studies have shown that VAMP8 can be ubiquitinated on K68, K72 and K75, which appears to target VAMP8 for degradation (64). Our MS analysis did not detect changes in ubiquitination upon EBOV infection on these residues, and we did not observe changes in VAMP8 abundance, suggesting that EBOV does not significantly promote degradative ubiquitination. Therefore, our studies identified new ubiquitination sites on VAMP8, which appear to reduce VAMP8’s activity in the autophagy pathway without affecting protein stability. We describe a potential function of VAMP8 ubiquitination in the autophagy pathway during trVLP infection, using overexpression of VAMP8 and either inhibition of autophagosome or enhancing autophagic flux. We found that inhibitors of autophagy reduce trVLP replication, whereas increasing autophagic flux enhanced replication.

TRIM6 has also been reported to play a role in autophagy (65), although the exact mechanism remains elusive. TRIM6 has been proposed to act as a positive modulator of mTORC1 (66), a regulator of the metabolic state that inhibits autophagy through ULK1 (67) and VAMP8 (46) inactivation. The fact that TRIM6 overexpression increases VAMP8 ubiquitination and also increases IFN-I signaling, suggests that there is an interplay between IFN and autophagy. However, since lack of VAMP8 ubiquitination enhances autophagy flux, it suggests that in this context TRIM6-dependent ubiquitination is not related to the autophagy mediated increased viral replication. Additional studies will also need to clarify whether ubiquitination of VP35 by TRIM6 would also affect autophagy and virus replication. Since VAMP8 interacts with both VP35 and NP proteins, which are known to be involved in the formation of replication complexes via condensates and liquid-liquid phase separation (41, 68), it is possible that VAMP8 plays a function in these replication complexes. Furthermore, the reduction in VAMP8 ubiquitination by VP35 could imply that the autophagic flux leading to enhanced viral replication may be regulated by EBOV-VP35 or other viral proteins.

In summary, we show ubiquitinome changes in RPTEC cells and non-human primates infected with EBOV, allowing us to determine changes in the host ubiquitination machinery, ubiquitinated residues of cellular factors at early and late times post infection, as well as changes associated to key cellular pathways, including IFN-I and autophagy. We show that VAMP8 SNARE protein plays a dual role in the virus replication: ubiquitination on VAMP8 K47 and K59 by TRIM6 enhances IFN-I induced antiviral responses, while non-ubiquitinated VAMP8 promotes viral replication likely via increased autophagic flux. We propose that modulation of VAMP8 ubiquitination is a conserved process among virus infections. Changes in VAMP8 ubiquitination switches its proviral role, via autophagy, to an antiviral function enhancing IFN signaling. This study provides new information on the interplay between autophagy and the antiviral response (Figure 12).

## Materials and methods

### Ethics statement

Mauritian cynomolgus macaques (*Macaca fascicularis*) were procured from Alpha Genesis Inc., a USDA-registered, OLAW-assured, AAALAC-accredited, and GLP-compliant supplier. All animal experiments were conducted under the University of Texas Medical Branch (UTMB) IACUC-approved protocol 2012114A. Animals were randomly assigned to EBOV or mock-infected groups using Microsoft Excel. Disease progression was monitored daily using an IACUC-approved clinical scoring system encompassing posture, activity, behavior, food consumption, respiration, and clinical manifestations. A cumulative score ≥9 constituted the predefined humane endpoint.

### Cells culture and treatments

HEK293T (ATCC CRL-3216) and HeLa (ATCC CRM-CCL-2) cells were maintained in DMEM (Gibco) supplemented with 10% FBS (Corning) and penicillin/streptomycin HyClone (100U/mL Penicillin, 100 μg/mL Streptomycin working concentrations) (VWR) and incubated at 37°C, 5% CO_2._ Propagation was performed by Trypsin-mediated desegregation and seeded in the corresponding format for experiments.

EBSS (Gibco) medium substitution was performed at the indicated times. MRT68921 Hydrochloride (1µM) and Berbamine (2.5, 10 and 15µM) (Selleck Chemicals) autophagy inhibitors, and lysosome acidification inhibitor Chloroquine (50µM) (Sigma) were used using the same final volume of DMSO or ddH_2_O as a control to a final concentration of 1% (v/v) with media culture.

### EBOV infections

RPTEC cells from 3 different donors were seeded at a density of 10 million cells per T-175 flask in 8 mL of Renal Epithelial Cell Basal Medium (Gibco) supplemented with 10% FBS. A total of nine T-175 flasks were prepared per donor. 16-18 h after seeding, cells were either infected with Ebola virus (EBOV), EBOV/VP35m, or mock-infected. Each flask received 8 mL of virus inoculum at a multiplicity of infection (MOI) of 3 plaque-forming units (PFU) per cell. Flasks were gently rocked to ensure uniform distribution of the inoculum and incubated at 37°C in a humidified atmosphere containing 5% CO₂. Cells were harvested at 8 or 24 h.p.i. unless otherwise specified. For proteomic analysis, approximately 5-6 million RPTEC cells were collected and subjected to simultaneous cellular lysis and viral inactivation using a 4% sodium dodecyl sulfate (SDS) solution prepared in sodium chloride–Tris–EDTA (STE) buffer. Cell suspensions were transferred to 1.5-mL microcentrifuge tubes and pelleted by centrifugation. Cell pellets were resuspended in 1 mL PBS 1X and washed twice with 1 mL of PBS 1X to remove residual culture medium and contaminants. Following the final wash, pellets were resuspended in 1 mL of 4% SDS in STE buffer and lysed by vigorous pipetting. Samples were subsequently incubated at 95°C for 15 min, with intermittent vortexing and manual inversion every 5 min to facilitate protein solubilization and complete pathogen inactivation. Following inactivation, samples were removed from high-containment facilities in accordance with institutional biosafety regulations or stored at −80°C until downstream proteomic processing and analysis

For in vivo NHP infections: six male cynomolgus macaques (*Macaca fascicularis*) were infected intramuscularly (IM) with 1,000 PFU of EBOV (Mayinga strain), which causes lethal disease in macaques, while six additional male macaques served as mock-infected controls. All animals were euthanized on day 6 in accordance with the IACUC-approved protocol.

Liver, lung, kidney, and spleen specimens collected from NHPs were processed within biosafety level 4 (BSL-4) containment for pathogen inactivation and subsequent proteomic characterization. Briefly, approximately 200 mg of tissue was homogenized using a TissueLyser and suspended to a final concentration of 20% (w/v) in 1.5 mL of STE buffer. Following homogenization, tissue suspensions were centrifuged to sediment coarse cellular debris, and the recovered supernatants were transferred into fresh microcentrifuge tubes. For chemical inactivation, SDS was added from a 10% (w/v) stock solution to achieve a final concentration of 4% SDS in total volume. Samples were mixed thoroughly to promote uniform detergent distribution and protein extraction. The lysates were then subjected to heat treatment at 95 °C for 15 min, with intermittent manual agitation (three mixing events during incubation) to enhance inactivation efficiency and protein extraction. The operating temperature of the heating apparatus was independently confirmed using a calibrated thermometer to ensure reproducibility. Heat-treated lysates were subsequently subjected to additional centrifugation to eliminate residual insoluble tissue components. The clarified, protein-containing supernatants were recovered in fresh tubes, whereas the sedimented material was discarded. Upon completion of the approved high-containment pathogen inactivation and sample-release procedures, tissue lysates were transferred outside BSL-4 containment and maintained at −80 °C pending downstream proteomic analysis.

### Proteomics processing

Protein concentration of SDS/STE lysates was determined by bicinchoninic acid (BCA) assay (Pierce BCA Protein Assay Kit, Thermo Fisher Scientific) according to the manufacturer’s instructions, using duplicate readings at λ = 562 nm after a 30-min incubation at 37°C.

For the ubiquitin-enriched NHP tissue samples, protein input was normalized to 10 mg per sample based on BCA quantification and processed in S-Trap Midi format, with SDS adjusted to 4–7% (w/v) prior to binding and reagent volumes scaled (up to 5×) for the 10-mg load. For the RPTEC cell samples, approximately 1mg was used. Samples were processed using the S-Trap by manufacturer’s instructions (Protifi). Peptides were eluted in 50% acetonitrile, 0.1% formic acid, dried by vacuum centrifugation, and quantified with a fluorometric peptide assay (Pierce) at λex = 390 nm / λem = 475 nm.

Ubiquitinated peptides were enriched from peptide digest per sample using the PTMScan HS Ubiquitin/SUMO Remnant Motif (K-ε-GG) kit (Cell Signaling Technology) per manufacturers instructions. Briefly, samples were resuspended in HS IAP bind buffer (pH adjusted above 7 with 0.5 M Tris base) and incubated with 20 µL antibody-bead slurry per sample for 2 h at 4°C with rotation. Beads were washed four times with ice-cold HS IAP wash buffer and twice with LC-MS-grade water; enriched peptides were eluted twice with IAP elution buffer, combined, dried, and resuspended in loading buffer. Un-enriched and K-ε-GG enriched peptide fractions were analyzed by data-independent acquisition (DIA) on a Thermo Fusion Orbitrap coupled to an Ultimate 3000 nanoLC. One µg of peptides was injected per run and separated over a 90-min gradient; MS spectra were acquired in the Orbitrap at 60,000 (MS1) and 30,000 (MS2). A spectral library was generated from six pooled RPTEC D4–6 peptide fractions (400–1,000 Da windows) acquired with the same LC-MS method. Pooled quality-control samples were injected to monitor LC-MS reproducibility.

### Bioinformatic analysis

For infections performed in human cell lines, raw mass spectrometry data of ubiquitin remnant-enriched peptides were analyzed using the Spectronaut algorithm (version 15.2) or FragPipe (version 23) to build spectral libraries from DDA data, identify peptides/proteins, localize ubiquitin remnant sites, and extract intensity information from DIA data (69). All data were searched against the *Homo sapiens* and *Macaca mulatta* reference proteome sequences in the UniProt database (one protein sequence per gene, downloaded on August, 2023 and September 2025 respectively) and Ebola virus (strain Mayinga-76) sequences (downloaded on September 13, 2021). Data were filtered to achieve a false discovery rate of 0.01 for peptide-spectrum matches, peptide identifications, and protein identifications. Search parameters included a fixed modification for carbamidomethyl cysteine and variable modifications for N-terminal protein acetylation, methionine oxidation, and lysine ubiquitin remnant modification. Peptide lengths from 7 to 52 amino acids were considered, and up to two missed cleavages were allowed. MS2 b and y ion types were utilized.

Statistical analysis of data and Log2-Fold Change calculation was conducted utilizing the MSstats package in R (70). Human and non-human primate data sets were analyzed separately. All data were normalized by equalizing median intensities, the summary method was Tukey’s median polish, and the maximum quantile for deciding censored missing values was 0.999, and multiple testing was corrected using the Benjamini-Hochberg procedure.

### Plasmids and siRNA

VAMP8 FLAG plasmid (Origene NM_003761) was mutated at lysine residues at positions 47 and 59 to generate the VAMP8 mut FLAG double mutant used throughout this work by using the DNA primers with the following sequences: K47R Fw: 5’ CTCCGCAACCGGACAGAGGATC3’ K47R Rv: 5’ ATCCTCTGTCCGGTTGCGGAGA3’, K59R Fw: 5’ GAGCACTTCCGGACGACATCG3’ K59R

Rv:5’GATGTCGTCCGGAAGTGCTCA3’. PCRs were performed with Phusion™ Plus DNA Polymerase (Thermo Fisher Scientific), methylated DNA degradation was performed with DpnI enzyme (New England Biolabs) and ligation prior to E. coli DH5α Chemi competent cells transformation was done with T4 DNA ligase (New England Biolabs). All plasmids were propagated with QIAGEN mini, midi or maxiprep kits following manufacturer’s instructions. Plasmid with the Firefly Luciferase downstream the ISG54-ISRE promoter has been described previously (71), Untagged VP35 was described previously (14), HA-TRIM6, HA Ub and His Ub have been described previously (13, 15). FUW mCherry-GFP-LC3 was a gift from Anne Brunet (Addgene plasmid # 110060) (72)

### siRNA-mediated VAMP8 knockdown

HEK293T cells were seeded in 24 well plates and 10 pmol of ON-TARGETplus 4 siRNAs pool used for VAMP8 KD (L-013503-00-0005) as well as the non-target control (D-001810-10-05) (Dharmacon) were diluted in OPTIMEM and incubated with RNAiMax (Thermofisher) following manufacturer’s instructions to a working concentration of 20nM for VAMP8 knockdown. Knock down was demonstrated by western blot analysis.

### Cell transfection

HEK293T Cells were seeded and transfected as previously described (15). Briefly, cells were seeded in the appropriate cell well format according to the assay to a confluence of 50%. 16-20 h after seeding, Mirus LT-1 transfection reagent mixed with the appropriate amount of plasmid at a 2.5µL:1µg ratio was diluted in OPTIMEM for 20 min at RT before adding it to the cells. For IP assays, cells were transfected for a total of 30 h unless indicated otherwise.

HeLa cells were seeded at a confluence of 70% and 16-20 h later were transfected with Lipofectamine 3000 (Thermo Fisher Scientific) following manufacturer’s instructions for 30h unless indicated otherwise.

### EBOV trVLP production

Based in the system developed by (40), HEK293T cells were seeded onto 100mm well plates at a confluence of 40% and transfected as indicated with the following plasmids:

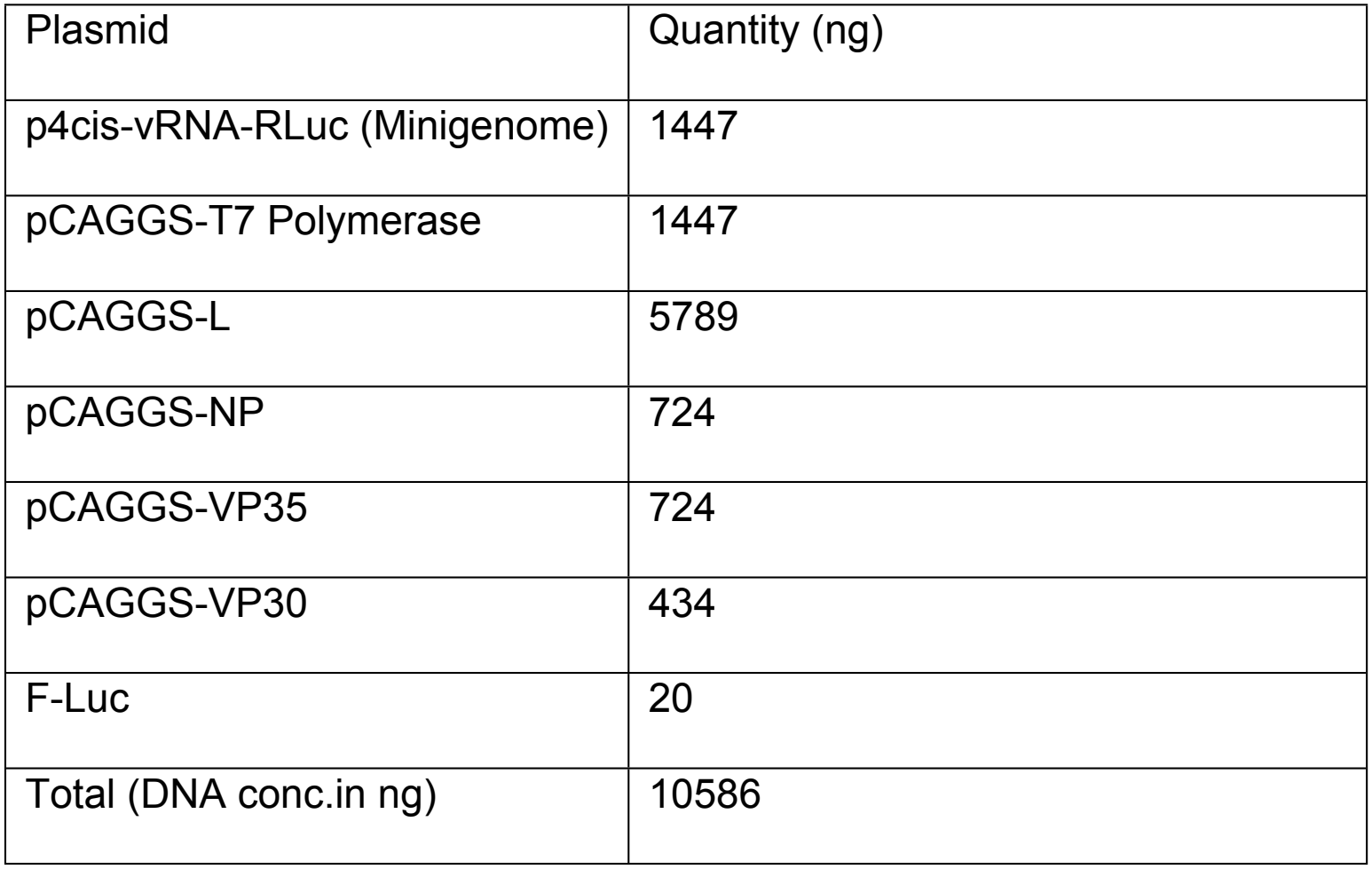

72 hours after transfection, cells were resuspended in 1mL PBS and 10µL were used for lysis with passive lysis buffer and luciferase readout. supernatant was collected and centrifuged at 4°C 300G for 10 min to pull down cell debris. 1mL aliquots were preserved at -80°C for single-thaw before use.

### trVLP Renilla Luciferase assay

HEK293T cells were seeded in 48 well plates and transfected with the protocol previously described (40) with minor modifications and using the following plasmids kindly provided by Dr. Mariano García-Blanco.

| Plasmid | Quantity (ng) |
|---|---|
| pCAGGS-L | 100 |
| pCAGGS-VP30 | 7.5 |
| pCAGGS-VP35 | 12.5 |
| pCAGGS-NP | 12.5 |
| TIM1 | 25 |
| Firefly-Luciferase | 5 |
| Total (DNA conc.in ng) | 172.5 |

24 hours after transfection, culture supernatant was removed by vacuum and 100µL of trVLPs diluted 1:1 with DMEM 10% FBS P/S were incubated with each well for 24 hours unless is indicated otherwise. After 24 hours, SN was removed with vacuum, and 1X passive lysis buffer (Promega) was added to cells and were incubated under agitation for 20’ at RT before total luminescence readout with Dual Glo Luciferase system (Promega) to calculate the Renilla luciferase to Firefly luciferase ratio. TIM1 is used in this trVLP assay since it is known to bind EBOV GP, and ectopic TIM-1 expression in poorly permissive cells enhances EBOV infection (73).

### Western blot

Cells growing in plates were treated as indicated in each experiment and supernatant was removed thoroughly by vacuum pump before lysis and protein extraction with RIPA buffer (NaCl 100mM, Tris-HCl pH 8.0 50mM, SDS 1% (w/v), Sodium deoxycholate 0.5% (w/v), and IGEPAL 1% (v/v)) supplemented with protease inhibitor cocktail 1X (Labviva), N-Ethylmaleimide (NEM) 3.2mM, and Iodoacetamide (2.2mM). By incubation with gently rocking at 4°C for 20’ before collection and centrifugation for 20’ at 4°C to separate cell debris. Supernatant was collected and mixed with 0.33 volumes of Laemmli 4X (Bio-Rad) for SDS-PAGE electrophoresis or immunoprecipitation by incubation with the corresponding antibody or antibody-bead complex. SDS-PAGE was done with Bio-Rad precast gels and Bio-Rad running buffer, protein transfer to PVDF membranes activated by MeOH incubation 10’ at RT was performed with Bio-Rad transfer buffer. After protein transfer, membranes were blocked by 30’ to 1h at RT with TBS-t (137 mM NaCl, 20 mM Tris, pH 7.6, Tween20 0.1% (v/v)) 5% w/v skim milk before washing in TBS-T twice and incubating with primary antibody diluted in TBS-T overnight at 4°C. After three washes with TBS-T at RT 5’ each, secondary antibody incubation was performed at RT for 2h before 3 washes as previously described. Development was performed with Thermo Scientific ECL solution or SuperSignal™ Femto Maximum Sensitivity Substrate. Antibodies used were the following:

|  |  |  |  |
|---|---|---|---|
| Sigma | FLAG M2 | F1804 | 1:2000 |
| Sigma | FLAG | F7425 | 1:2000 |
| Cell signaling | SQSTM1/p62 | 5114 | 1:500 |
| Cell Signalling | VAMP8 | 13060 | 1:200 |
| Cell Signaling | LC3B | 2775 | 1:1000 |
| Invitrogen | 6x-His (HIS.H8) | MA1-21315 | 1:500 |
| CellSignaling | K48-linkage Specific Polyubiquitin | 8081S | 1:1000 |
| Abcam | K63-linkage-specific Polyubiquitin | BML-PW0600-0100 | 1:500 |
| Kerafast | VP35<br>C-Terminal [6C5] | Kf-Ab01229-2.0 | 1:1000 |
| Sigma | actin | A1978- 100 ul | 1:10, 000 |
| MilliporeSigma | HA | H6908-.2ML | 1:2000 |
| Enzo Life Sciences | Ubiquitin (HRP conjugated) | BML-PW0935-0100 | 1:2000 |
| Thermo Fisher | V5 | R960-25 | 1:1000 |

### Immunoprecipitation

For protein immunoprecipitation (IP), HEK293T cells were lysed with RIPA buffer.10% of the cell lysate (whole cell lysate, WCE) was used as a control for equal input sample, and the rest was and incubated with antibody or beads overnight at 4°C with gentle rocking. Beads were separated by centrifugation and washed with ice cold RIPA 6 times for 1 min by gentle rocking before centrifugation and resuspension in Laemmli 2X buffer + 5% β-ME v/v as reducing agent for elution. Half of the elution was analyzed by western blot. The aliquoted WCE was used as input.

For denaturing pulldown HEK293T cells were lysed with RIPA with 50mM Imidazole (Sigma) as previously described (13) 10% of lysate was aliquoted and 90% was incubated with Ni-NTA agarose beads at 4°C overnight with gentle rocking. Beads were pulled by centrifugation and 7 1-minute washes with ice cold urea buffer (50 mM Tris-HCl pH 8.0, 6 M urea, 350 mM NaCl, 0.5% (v/v) IGEPAL CA-630, 40 mM imidazole) before centrifugation and resuspension in Laemmli 2X buffer + 5% β-ME v/v for elution. Half of elution was analyzed for western blot with half of the aliquoted WCE as input.

The beads used were EZview™ Red Anti-HA Affinity Gel (Sigma), EZview™ Red ANTI-FLAG® M2 Affinity Gel (Sigma), Pierce Protein A/G Agarose (Thermo fisher), and Qiagen Ni-NTA agarose.

### Confocal microscopy assays

HeLa cells were grown on glass coverslips until 80% confluence and transfected with Lipofectamine 3000 (Thermo Fisher Scientific) with the indicated plasmids for 30h before fixation with 4% paraformaldehyde (PFA) (Sigma) 20 min at RT, washed with PBS and permeabilized with 0.5% Triton X100 (v/v) in PBS 1X for 5 min at RT before washing with PBS and blocking with 0.5% porcine skin gelatin (Sigma) in PBS 1X 1h at RT, washing with PBS1X and incubation overnight with primary antibody at 4°C.

Secondary antibodies were used at 1:200 concentration for incubation for 1h at RT and after 2 washes with PBS 1X, cells were incubated with DAPI (VWR) at a 1µg/mL concentration for 10 min before mounting with FluorSave^TM^ reagent (Merck).

All confocal micrographs were taken with Leica STED 800 Microscope and exported with LAS-X desktop version. Pearson’s colocalization coefficient was obtained with ImageJ’s JACoP plugin (https://pubmed.ncbi.nlm.nih.gov/17210054/) and plotted with GraphPad Prism.

Antibodies used were the following:

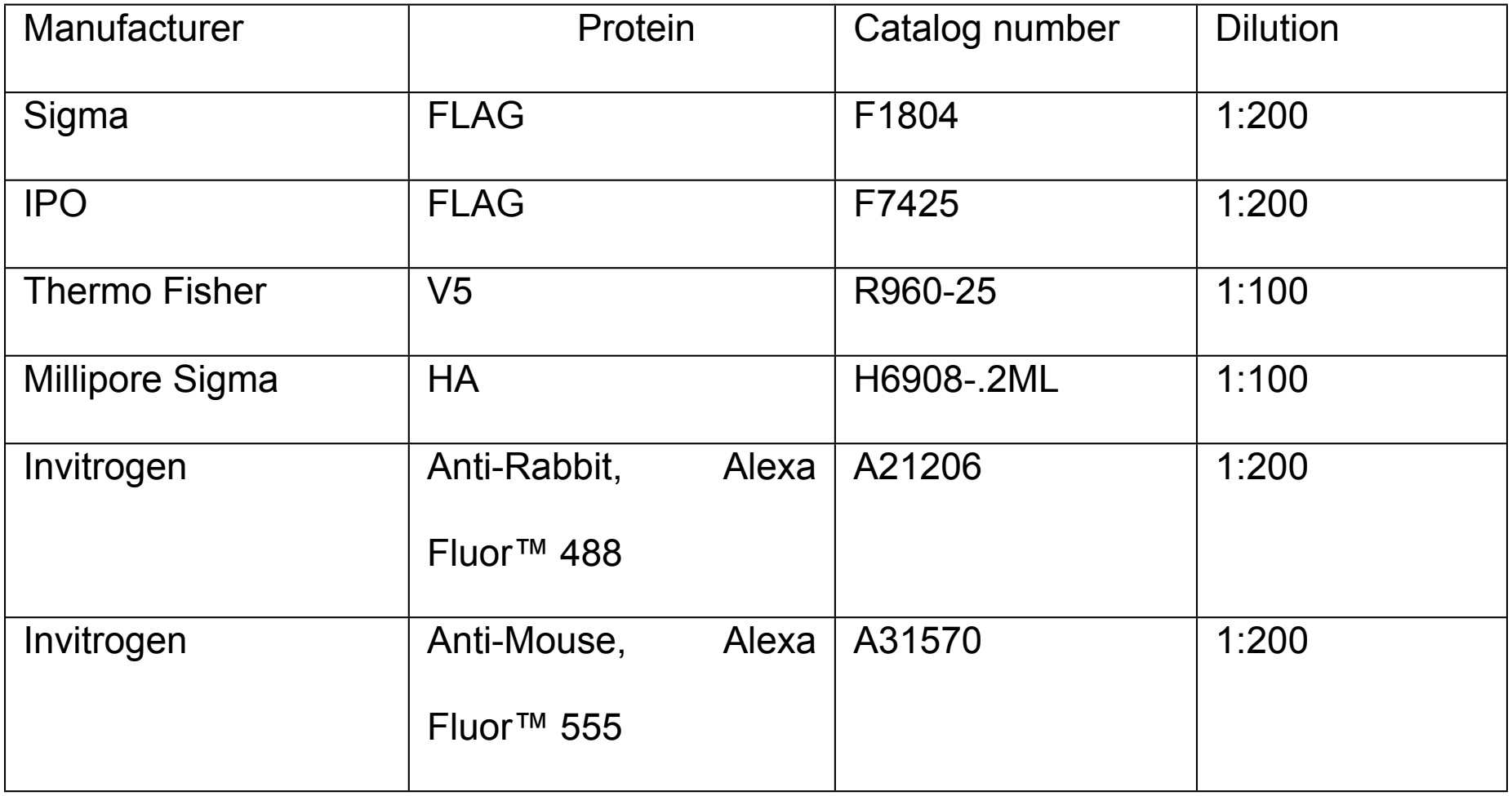

| Manufacturer | Protein | Catalog number | Dilution |
|---|---|---|---|
| Sigma | FLAG | F1804 | 1:200 |
| IPO | FLAG | F7425 | 1:200 |
| Thermo Fisher | V5 | R960-25 | 1:100 |
| Millipore Sigma | HA | H6908-.2ML | 1:100 |
| Invitrogen | Anti-Rabbit, Alexa Fluor™ 488 | A21206 | 1:200 |
| Invitrogen | Anti-Mouse, Alexa Fluor™ 555 | A31570 | 1:200 |

### ISRE Luciferase Reporter Assay

HEK293T cells were grown in 48 well plates and transfected as previously described (71).with 30ng of ISRE-Luciferase plasmid, 50ng of empty vector or VAMP8-FLAG plasmid, and 5ng of Renilla luciferase for 30h before treatment with 500U/ml Human Interferon Beta (Pbl) for 24 h, supernatant removal and lyse with passive lysis buffer for 20 min at RT before dual luciferase reading and 25% of the total lysate was used for western blot.

### Autophagic flux determination

HeLa cells were transfected with FUW mCherry-GFP-LC3 plasmid for 24 hours and treated as indicated in figure 8B. Autophagosome and Lysosome count per cells were determined by confocal microscopy using ImageJ to generate mCherry and GFP-mCherry overlap masks.

HEK293T cells under control and experimental conditions were treated with Chloroquine 50µM final concentration (or ultrapure ddH_2_O vehicle control before harvest and LC3BII (lipidated form present in endosomes) levels are measured through immunoblotting assay normalizing by acting as loading control. Autophagic flux is calculated by subtraction of LC3BII levels of vehicle-treated sample to the QC treatment condition and autophagic flux comparisons are made between control and experimental conditions as indicated in Figure 8C (45).

## Statistics

Graphs and statistical analysis were performed in GraphPad Prism 11.1. A two-tailed t test was used for comparison between two groups, and one-way ANOVA with Tukey’s post-test was used for three or more groups comparisons. *, **, *** and **** indicate P ≤ 0.05, 0.01, 0.001 and 0.0001 respectively.

## Funding acknowledgement

This project was funded by NIH/NIAID grant PO1 AI150585. LCMS work was also supported by the Cancer Prevention Research Institute of Texas (CPRIT) grant number RP250644.

## Data Availability statement

Mass Spectrometry data for both RPTEC and NHPs was deposited in the ProteomeXchange via the PRIDE database. **Project accession:** PXD087582.

## Author contributions

**Conceptualization:** Yoatzin Peñaflor-Téllez and Ricardo Rajsbaum.

**Investigation:** Yoatzin Peñaflor-Téllez, Padmanava Behera, Joaquín Moreno-Contreras, Tarani Kanta Barman, Shailendra Chauhan Mass Spectrometry analysis: William K. Russell, Jeffrey R. Johnson.

**Supervision:** William K. Russell, Jeffrey R. Johnson, Mariano A. García-Blanco, Alexander Bukreyev, Ricardo Rajsbaum.

**Writing – original draft:** Yoatzin Peñaflor-Téllez and Ricardo Rajsbaum.

**Writing – review & editing:** Yoatzin Peñaflor-Téllez, Padmanava Behera, Joaquín Moreno-Contreras, Tarani Kanta Barman, Shailendra Chauhan, Mariano A. García-Blanco, William K. Russell, Jeffrey R. Johnson, Alexander Bukreyev, Ricardo Rajsbaum.

---

**Supplementary Table 1 legend:** K-ε-GG peptides detected by mass spectrometry and Log2-Fold Change in WT EBOV- and EBOV/VP35m-infected RPTECs

